# rnaModScan: context-aware deep learning-based filtering of nanopore m^6^A and inosine calls

**DOI:** 10.64898/2026.11.25.769317

**Authors:** Hiroki Ueda, Genta Nagae, Hiroyuki Aburatani, Atsushi Kaneda

## Abstract

Nanopore direct RNA sequencing (DRS) can detect multiple RNA modifications, but false-positive background calls complicate *transcriptome*-wide analysis. We developed rnaModScan, a deep learning filter that integrates Dorado scores for all eight modification types with local sequence, repeat, and per-read alignment features to distinguish *N*^6^-methyladenosine (m^6^A) and inosine candidates from background calls. Using public RNA004 data, we evaluated site classification by grouped five-fold cross-validation and assessed transfer to HeLa cellular RNA using model weights fitted exclusively to HEK293T cellular RNA and unmodified in vitro-transcribed controls. For m^6^A sites outside the canonical DRACH motif, filtering removed 92.85% of the Dorado/modkit candidates while retaining 93.34% of their original matches to the GLORI reference map. The F1 score relative to DRS-covered GLORI sites increased from 3.04% to 26.76%. For inosine, filtering removed 83.44% of the candidates while preserving 99.86% of their original Slic-seq matches, and the reference-map F1 score increased from 5.22% to 22.05%. Filtering also brought the motif, repeat, and transcript-position distributions of retained candidates closer to those in the orthogonal short-read maps generated by GLORI and Slic-seq. These results support rnaModScan as a practical complement to Dorado-based RNA004 analysis for prioritizing transcriptome-wide m^6^A and inosine candidates.

Availability: rnaModScan is available at https://github.com/uedaLabR/rnaModScan and archived in Zenodo (https://doi.org/10.5281/zenodo.24546829).

## Introduction

RNA modifications in coding and noncoding RNAs can influence RNA processing, stability, and translation, making accurate transcriptome-wide mapping important for understanding gene regulation and cellular function. Conventional reverse transcription and PCR amplification do not preserve the chemical identities of RNA modifications in DNA. Nanopore direct RNA sequencing (DRS) instead links modification-associated signals to the sequences of individual RNA reads. RNA004 chemistry and improved basecalling have expanded detection, although benchmarks still report frequent, context-dependent false positives and cross-reactivity between modification types [1–4].

Short-read methods traditionally map RNA modifications through modification-specific chemical, biochemical, or antibody signatures, generally targeting one modification type at a time. Inosine chemical erasing (ICE) blocks reverse transcription through inosine cyanoethylation [5]; its extension, ICE-seq, detects editing through selective loss of inosine-containing reads [6]. More recently, specific ligation of inosine-cleaved sequencing (Slic-seq) introduced selective ligation after inosine-specific cleavage [7]. Methods for other RNA modifications have been developed in parallel, including antibody enrichment or crosslinking in m^6^A-seq/MeRIP-seq (methylated RNA immunoprecipitation sequencing) and miCLIP (m^6^A individual-nucleotide-resolution crosslinking and immunoprecipitation) [8–10], GLORI (glyoxal and nitrite-mediated deamination of unmethylated adenosines) for m^6^A, and bisulfite sequencing for 5-methylcytosine (m^5^C) [11–12]. Pseudo-seq and Ψ-seq detect pseudouridine through reverse-transcription signatures induced by the carbodiimide reagent CMC [13–14].

Nanopore sequencing can detect multiple RNA modification types in one dataset without modification-specific antibodies or chemical derivatization. Smith et al. demonstrated modification-associated ionic-current and basecalling changes in bacterial 16S rRNA [15], and Workman et al. extended direct RNA analysis to human poly(A) transcripts, including modifications and tail lengths [16]. Early tools included Tombo for detecting modification-associated ionic-current shifts [17]; Nanocompore and xPore also analyze ionic currents [18–19]. EpiNano and ELIGOS use modification-associated basecalling errors and quality changes [20–21]. Uncalled4 improves raw-signal alignment for modification analysis [22]. Neural-network methods include our current-signal-based tools nanoDoc and nanoDoc2 [23–24] and, for mRNA analysis, m6Anet and m6ATM for m^6^A [25–26] and CHEUI for m^6^A and m^5^C [27].

With RNA004 chemistry, Dorado (Oxford Nanopore Technologies) combines basecalling with pretrained deep-learning models to score m^6^A, inosine, m^5^C, pseudouridine, and four 2′-*O*-methylated nucleotides at individual bases in each read without a matched unmodified control for each sample [28]. These scores capture modification-associated nanopore signals and complement approaches based on basecalling errors. Biological context can further prioritize candidates because modification enzymes have sequence and structural preferences.

DRACH is the predominant m^6^A motif (D=A/G/U, R=A/G, H=A/C/U; modification at the central A). More than 80% of HeLa CLIP-seq m^6^A sites were reported within DRACH [29], although the major m^6^A writer METTL3 also methylates near-canonical non-DRACH sites [30]. The original m6Anet and m6ATM workflows focused on DRACH, whereas CHEUI examined broader contexts, motivating evaluation of non-DRACH candidates rather than exclusion by motif alone. In A-to-I editing, ADAR enzymes deaminate adenosine to inosine in double-stranded RNA. Human editing sites are abundant in Alu repeats [31], whose inverted copies can form double-stranded RNA.

In genomic variant calling, neural networks distinguish genuine variants from sequencing and mapping errors by learning local read-alignment patterns, including neighboring mismatches and base qualities. DeepVariant identifies germline SNPs and small indels; NeuSomatic and DeepSomatic identify somatic variants [32–34]. In RNA modification analysis, non-neural methods using basecalling-derived features include EpiNano and ELIGOS [20–21] and JACUSA2, which compares substitutions and indels across conditions [35]. These approaches motivate combining local sequence and read-alignment features in a neural-network filter for RNA modification candidates.

Using RNA004 cellular RNA data and unmodified in vitro-transcribed (IVT) controls, Zou et al. [4] compared Dorado and m6Anet against HEK293T GLORI and HeLa eTAM-seq maps [36]. Their comparison was restricted to exonic DRACH sites, where Dorado showed higher recall and stronger agreement with reference modification fractions, although false-discovery rates remained substantial. This leaves unresolved how to prioritize non-DRACH candidates reported by both GLORI and Dorado. False positives for other modification types also remain a challenge [1–3].

Background calls can be reduced by generating unmodified IVT RNA from each sample and excluding or adjusting calls also observed in the control [1,2,4]. Because transcript abundances vary, one sample’s control may inadequately cover transcripts expressed in another. Premature termination of reverse transcription in cDNA-based in vitro transcription workflows can limit full-length template recovery [37]. Preparing and sequencing additional controls also increases work and cost. These constraints motivate filters trained on existing cellular/IVT data that do not require a new matched IVT control for each sample.

Here we present rnaModScan, a deep learning filter for Dorado m^6^A and inosine candidates that jointly models scores for all eight modification types, local sequence context, repeat presence, and read-level features. We characterize modification-specific background patterns in cellular and IVT RNA, then assess the joint classifier through grouped cross-validation and application of HEK293T-fitted weights to HeLa cellular RNA. Comparisons with short-read modification maps quantify candidate reduction and retention of reference-supported sites, particularly non-DRACH m^6^A and inosine.

## Materials and methods

### Evaluation overview

We assessed classification performance by grouped five-fold cross-validation using labeled site–sample records from HEK293T and HeLa cellular RNA and IVT controls. Reference-supported cellular RNA sites served as positive examples, and predominantly IVT-derived records served as background examples, allowing discrimination among m^6^A, inosine, and false-positive classes to be evaluated.

We separately assessed transcriptome-wide filtering and transfer between cell lines by fitting model weights to HEK293T cellular/IVT records and applying the resulting classifier to HeLa cellular RNA candidates. Only HEK293T data were used for weight fitting and epoch selection. This analysis measured candidate reduction and retention of sites supported by GLORI and Slic-seq, orthogonal short-read modification-mapping methods.

The software includes a model refitted on all labeled HEK293T and HeLa records. This pooled model was not independently tested; the performance estimates reported here come from the five-fold tests and the HEK293T-trained HeLa analysis.

### Datasets and modification calling

We reanalyzed the public RNA004 datasets (PRJEB80229) generated by Zou et al. [4], comprising HEK293T and HeLa cellular RNA and corresponding unmodified IVT controls for each cell line. These datasets were originally used to benchmark Dorado and m6Anet. Here, we used them to develop a joint filter for m^6^A and inosine calls using local sequence and read context.

Dorado 2.1.2 in RNA004 super-accuracy mode (v6.0.0) was used for basecalling. Reads were aligned to the GRCh38 reference genome using the integrated minimap2 aligner (2.31-r1302) in Dorado [38], with splice-aware alignment guided by GENCODE v44 exon-junction annotations [39]. The cellular RNA datasets contained approximately 5.8–7.9 million primary mapped BAM records, whereas the IVT datasets contained 9.9–19.0 million (Supplementary Table S1). Read-level modification calls at each genomic site were aggregated using modkit 0.6.4 pileup [40].

Commands, model identifiers, and sample-specific score thresholds are provided in Supplementary Methods S1.

Candidate sites required a depth of ≥10, at least three reads called as the target modification, and a modification-call fraction (AF) of ≥0.10. AF was defined as the number of threshold-qualified target-modified reads divided by the covered-read count, including confidence-filtered, different-base, and no-call observations but excluding deletions and reference skips (Supplementary Methods S1). At each read/base, modkit selected the most probable canonical or modified state. A read counted as target-modified only when that target was selected and its probability met the sample-specific pass cutoff, estimated at the 10th percentile separately for each canonical base. The sample-specific cutoffs and complete coverage definition are provided in Supplementary Methods S1. Candidates were compared with single-base-resolution short-read maps, with a published-site match requiring agreement in GRCh38 position, strand, and modification. Reference maps were matched to each cell line and supplemented with applicable entries from RMBase 3.0, which integrates published RNA modification datasets [41].

Positive m^6^A sites were obtained from GLORI [11], whereas inosine sites were from Slic-seq [7] and applicable HeLa BACS maps [42]. The assay maps and sites in RMBase 3.0 defined positive training labels; HeLa application metrics used the assay-specific references described below. The m^5^C-TAC-seq and pseudouridine maps from BID-seq, PRAISE, and BACS were used for descriptive comparisons and independent known-site filtering of m^5^C and pseudouridine candidates [42–45]. These maps were not used to construct neural-network target labels, which were restricted to the m^6^A, inosine, and false-positive classes.

Supplementary Table S2 lists the source studies, accessions, cell lines, and dataset roles. The original Dorado/modkit candidate counts before filtering (Figure 1A–E) and short-read map overlaps (Figure 1F–G) are provided in Supplementary Table S3. Figure 2A outlines the candidate selection and independent retention rules.

**Figure 1.**
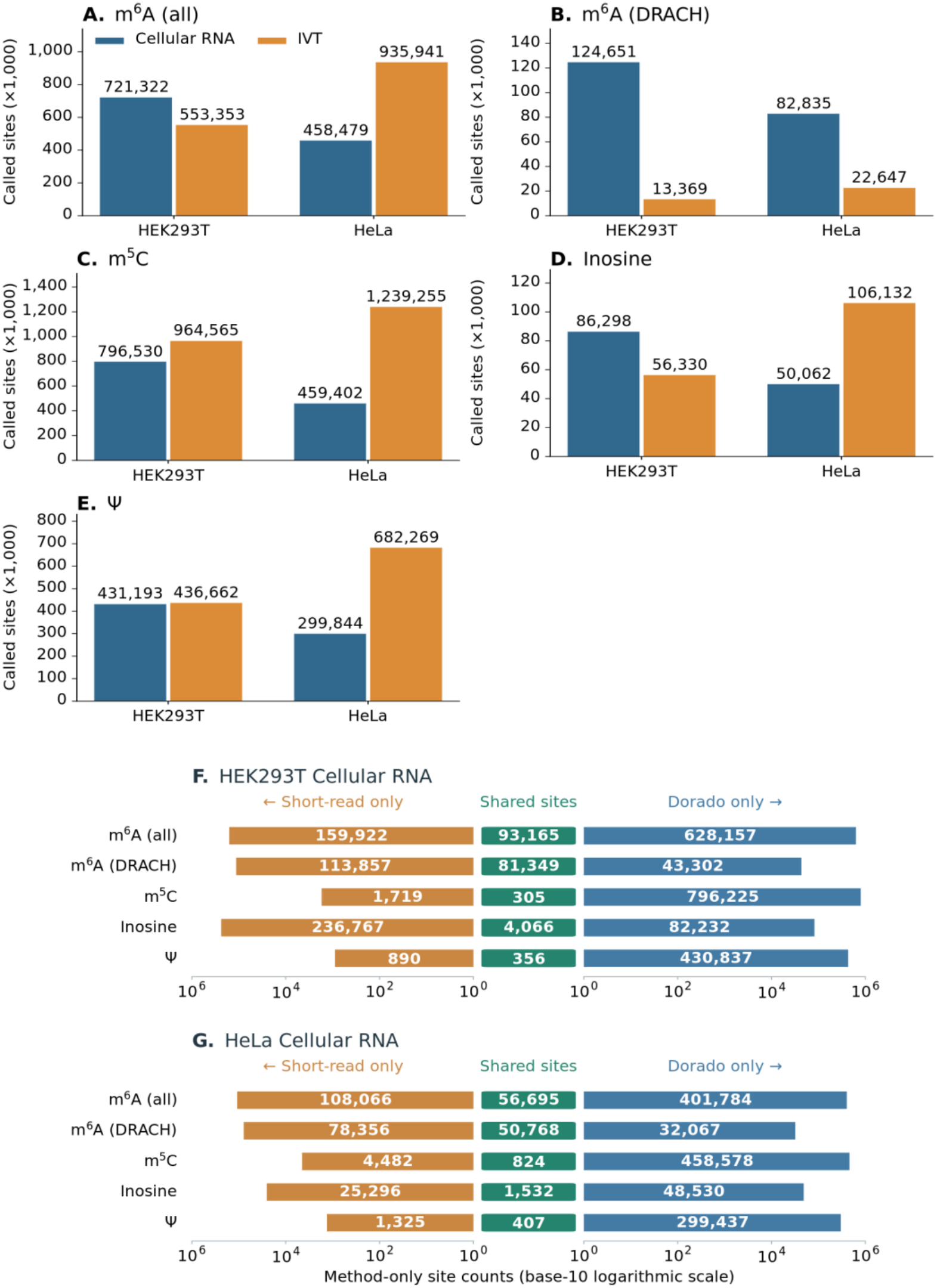
Dorado candidate counts and overlap with short-read modification maps. Candidates in HEK293T and HeLa cellular/in vitro-transcribed (IVT) RNA are shown for (A) all m^6^A, (B) DRACH m^6^A, (C) m^5^C, (D) inosine, and (E) pseudouridine. Candidates required a depth of ≥10, at least three target-modified reads, and a modification-call fraction (AF) of ≥0.10. Shared and method-specific cellular RNA sites are shown for (F) HEK293T and (G) HeLa. Green cells show shared counts; orange and blue bars show short-read-only and Dorado-only counts, respectively, on matching logarithmic axes. DRACH rows restrict both sets to that motif. Counts are given in Supplementary Table S3. The HeLa inosine reference in this figure combines Slic-seq and BACS; Figure 4 uses Slic-seq alone. Alt text: Bar charts compare modification-candidate counts in cellular RNA and unmodified in vitro-transcribed (IVT) controls. Adjacent count diagrams compare cellular candidates with published modification maps. DRACH m^6^A has substantially greater reference overlap than non-DRACH m^6^A, inosine, m^5^C, and pseudouridine do; IVT samples also produce many modification calls.

**Figure 2.**
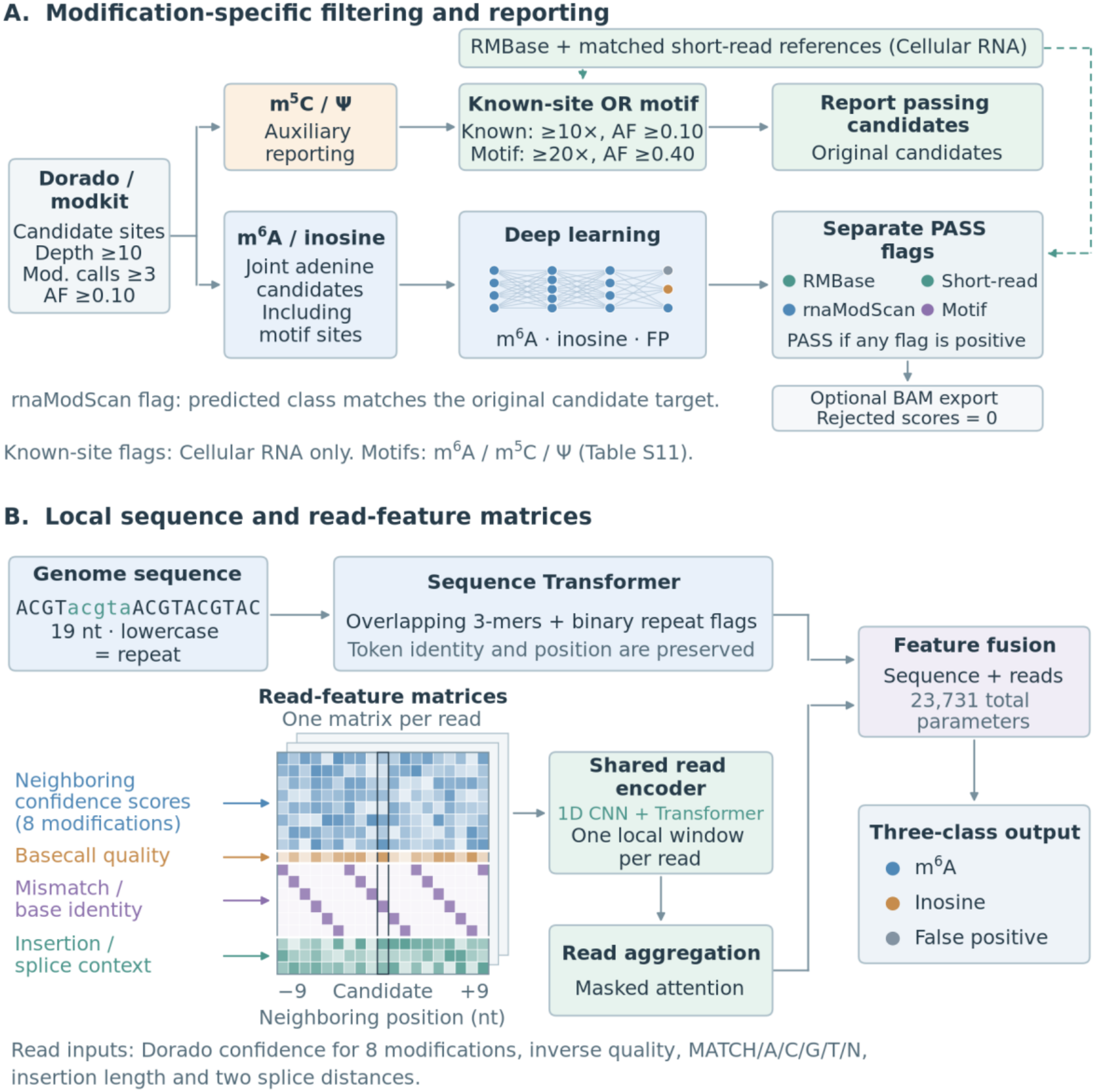
Filtering strategy and neural network architecture. (A) m^6^A and inosine candidates enter a joint classifier. For practical reporting, additional rules retain original candidates at known modification sites or through the branch labeled Motif. For m^6^A, this branch combines DRACH and canonical METTL16-associated UAC[m^6^A]GAGAA retention. For RNA, D = {A,G,U}, R = {A,G}, and H = {A,C,U}; DRACH targets the central A, whereas the canonical nonamer targets A at position 4. Each enabled motif rule applies only to original threshold-qualified candidates. An auxiliary branch reports m^5^C and pseudouridine candidates through known-site or motif rules (Supplementary Tables S11–S12). (B) Separate branches encode the local reference sequence with repeat flags and per-read features over a 19-nucleotide window. A shared one-dimensional convolutional neural network (1D CNN) and lightweight Transformer encode each read; attention pools these representations before combination with the sequence branch. The softmax output assigns candidates to the m^6^A, inosine, or false-positive class (false_positive in the software output). The model has 23,731 trainable parameters (Supplementary Tables S5–S6). Alt text: Workflow diagram showing candidate selection, joint m^6^A and inosine classification, and independent known-site and motif retention. A second diagram shows separate sequence/repeat and read-feature branches. Read representations are pooled by attention and combined with the sequence representation to predict m^6^A, inosine, or false positives.

### Training set preparation

Training sets were constructed for m^6^A and inosine, with one example representing one site (genomic position and strand) in one sample. Cellular RNA candidates matching cell-line-specific short-read maps or applicable RMBase 3.0 entries were labeled positive. An IVT-background override changed the target label to negative if the corresponding IVT record at the same position and strand had at least three target calls and AF_IVT ≥0.60 × AF_native, even for a reference-supported candidate (Supplementary Methods S2).

Negative examples were derived primarily from IVT controls, with additional negatives sampled according to the procedure in Supplementary Methods S2. Absence from a reference map alone was not used to label a cellular RNA site as negative. The pooled dataset contained 548,735 labeled site–sample records, of which 325,971 were from HEK293T. Supplementary Table S4A–B lists the class counts, sources of negative examples, and subsets used for five-fold evaluation and HEK293T-only training.

After target-specific labels were merged by sample, genomic position, and strand, each eligible record was assigned an integer label for one of three mutually exclusive classes: m^6^A, inosine, or false positive (false_positive). Dual-positive records were excluded, and cellular RNA records entered the false-positive class only when both target labels were explicitly negative (Supplementary Methods S2 and S5).

### Local features and neural network architecture

For each candidate site, we extracted a 19-nucleotide window spanning nine bases on either side and randomly sampled up to 300 aligned reads. Reference-sequence and read-level information within this window were supplied to a neural network that classified the site as m^6^A, inosine, or false positive. Read-level modification scores covered eight types reported by Dorado: m^6^A, inosine, m^5^C, pseudouridine, and 2′-*O*-methylated A/C/G/U. Scores were scaled from 0 to 1.

Inputs enter two separate branches (Figure 2B). The sequence branch encodes overlapping reference 3-mers and repeat-presence flags using a Transformer with two attention heads. For each sampled read, the read branch receives the eight modification scores, basecall quality, matches to the reference and identities of mismatching bases, insertion lengths, and distances to splice junctions on that read. Deletions and skipped positions are handled by the missing-base encoding described in Supplementary Methods S3.

For each read, a single-layer one-dimensional convolutional neural network (1D CNN) with 16 filters and a kernel size of three extracts local patterns. A Transformer with two attention heads and an eight-dimensional key representation per head then models relationships across positions. The number of attention heads and the learning rate were selected during pooled model development by inspecting the convergence of the training and validation learning curves.

Attention then pools the read representations into a site-level summary. This summary is combined with the sequence-branch representation to produce softmax scores for the m^6^A, inosine, and false-positive classes (Figure 2B). The model has 23,731 trainable parameters. Supplementary Methods S3–S4, Tables S5–S6, and Figure S1A–B describe the feature encodings and architecture.

### Grouped five-fold evaluation

Five-fold grouped evaluation used pooled HEK293T and HeLa cellular/IVT site records. Sites with overlapping sequence windows were kept in the same group across all samples before partitioning (Supplementary Methods S5). Groups were allocated across five test folds by record count, without using labels or feature values. In each fold, 10% of the remaining groups were used for validation and the rest for training, giving training, validation, and test proportions of approximately 72%, 8%, and 20%, respectively. Each fold used 394,753–395,427 training, 43,561–44,235 validation, and 109,747 reserved test records (Supplementary Table S4B). Class weights were calculated from each training subset. Training used the Adam optimizer with a learning rate of 0.0003, a batch size of 16, and a maximum of 20 epochs. Early stopping ended training when validation loss failed to improve for three consecutive epochs. The checkpoint with the lowest validation loss was evaluated on the reserved test groups. Metrics are the equally weighted mean ± sample standard deviation (SD) across the five test folds (Figure 3A–D; Supplementary Methods S5).

**Figure 3.**
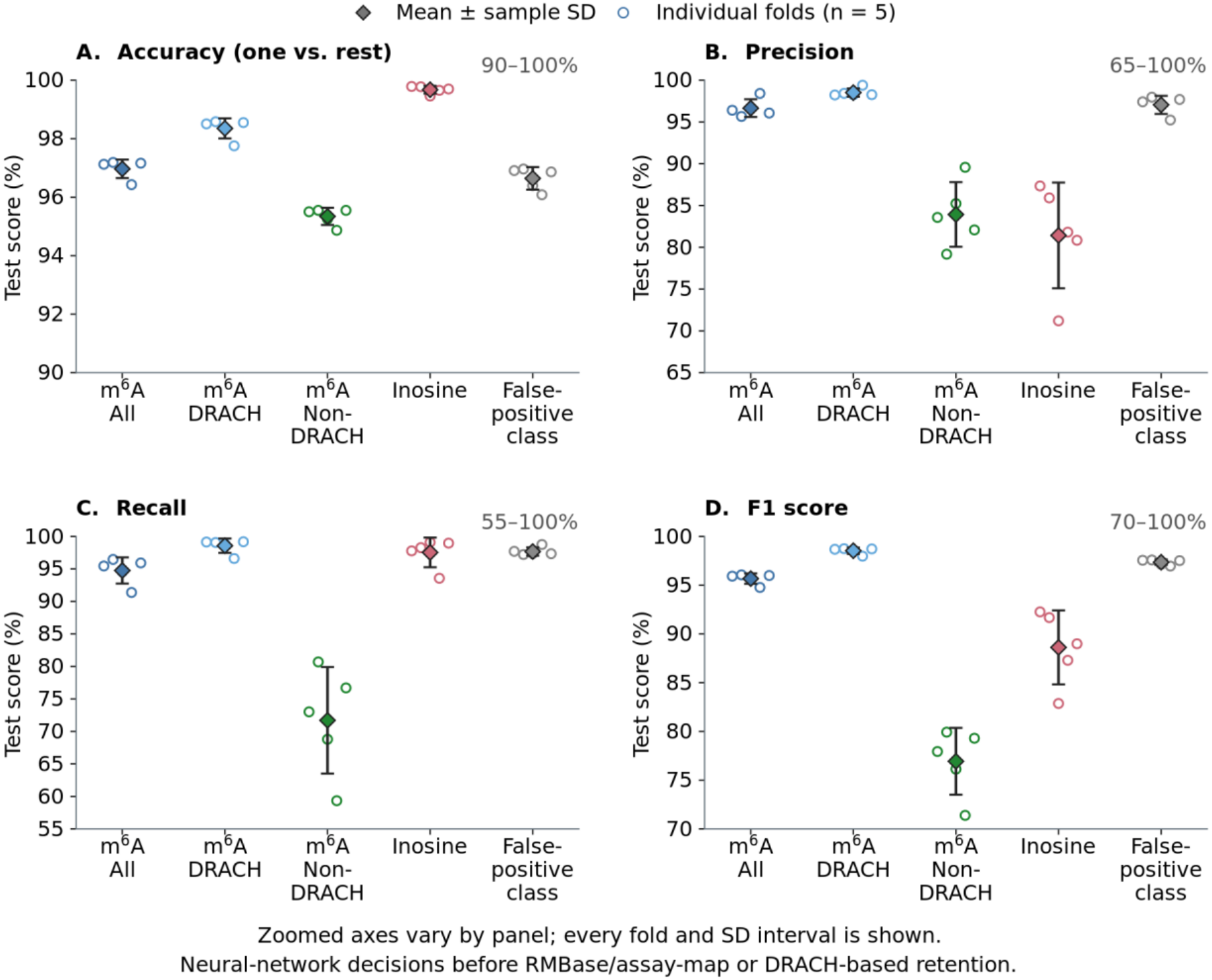
Grouped five-fold classification performance on constructed labeled site–sample records. (A) One-versus-rest accuracy, (B) precision, (C) recall, and (D) F1 score. Diamonds and error bars indicate mean ± sample SD; open circles show the five reserved test sets, evaluated with validation-selected checkpoints. Axis ranges for A–D are 90–100%, 65–100%, 55–100%, and 70–100%, respectively. Metrics compare neural network predictions with labels derived from published sites and IVT controls; motif-specific metrics use their respective strata. These grouped-fold models are distinct from the HEK293T-only model applied to HeLa in Figures 4–5. Definitions and source counts are in Supplementary Methods S5, Table S10, and the Figure 3 worksheet. Alt text: Four panels show accuracy, precision, recall, and F1 scores across five grouped test folds, with individual fold values and means ± standard deviations. DRACH m^6^A performs best; non-DRACH m^6^A has lower recall and F1 scores. Inosine classification has high recall with greater variation in precision.

### Input-replacement analysis

To identify the inputs on which the fitted classifier depended, we used the model from the first grouped cross-validation run (fold 0), selected at the epoch with the lowest validation loss. With its weights fixed, we evaluated this model on all 109,747 site–sample records in its held-out test set. One input group at a time was replaced with matched values from other observed records: reference sequence, repeat information, the eight modification scores at the candidate base or at neighboring bases, or basecall quality. F1 changes were summarized across three random replacement draws (Supplementary Methods S11).

### Transcriptome-wide HeLa evaluation

To assess transfer between cell lines, we trained a separate model using only HEK293T cellular/IVT data and applied it to HeLa cellular RNA candidates. HEK293T-only validation selected eight epochs, after which the model was refitted on all labeled HEK293T records. HeLa data were excluded from weight fitting and epoch selection for this analysis, although the architecture, features, and training settings had been developed using pooled data from both cell lines. Genomic loci shared between the cell lines were retained. Classifier outputs were compared with GLORI sites for m^6^A and Slic-seq sites for inosine. Before/after comparisons used the same adenine-target pileup positions with original DRS depth ≥10 and matched reference sites by GRCh38 position, strand, and modification. Metric definitions and denominators are given in Supplementary Methods S5 and Table S7.

For the DRACH comparison, GLORI [11] provided the reference m^6^A sites. We evaluated m6Anet 2.1.0 using its official HEK293T_RNA004 model [46] at a site-probability threshold of 0.8, with thresholds of 0.7 and 0.9 examined in the supplement. The full DRACH GLORI catalog is used in Figure 4A, whereas the DRS-covered references are used in Figure 4B–C and Supplementary Table S7. For the m6Anet comparison, the full GLORI and rnaModScan DRACH sets were retained rather than using m6Anet-scored sites only (event alignment and coverage conditions detailed in Supplementary Methods S8).

**Figure 4.**
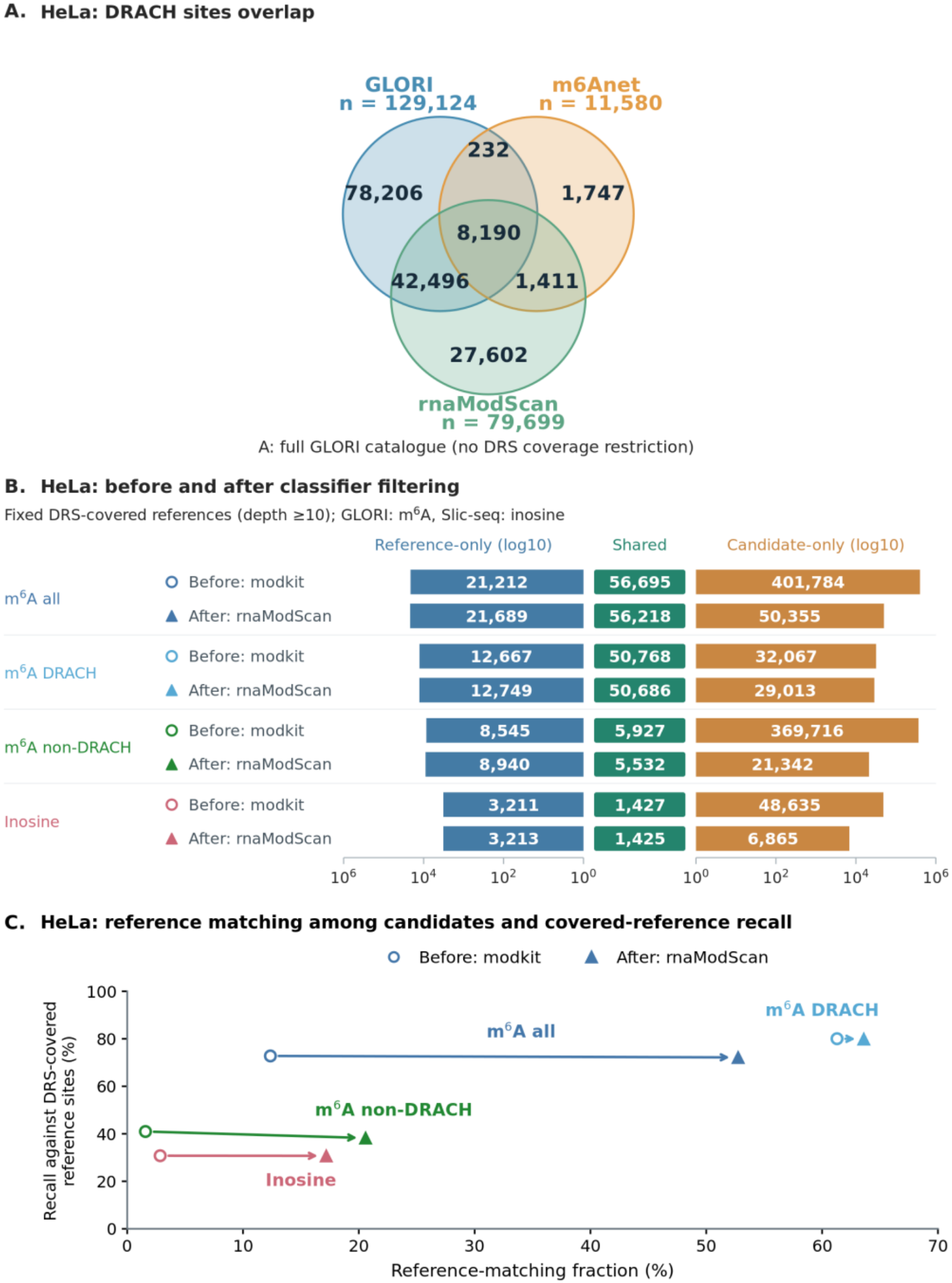
HeLa cellular RNA reference comparisons and classifier filtering. (A) DRACH m^6^A sites from the full GLORI catalog, m6Anet (site probability ≥0.8), and the HEK293T-trained rnaModScan classifier. Matches require identical GRCh38 positions and strands. The circles in A are schematic and their areas are not proportional; m6Anet transcript-isoform calls are collapsed by maximum probability. (B) Paired Before/After rows compare original Dorado/modkit candidates and classifier-retained same-target calls with GLORI m^6^A or Slic-seq inosine sites covered by at least 10 original direct RNA sequencing (DRS) reads. Rows show all m^6^A, DRACH m^6^A, non-DRACH m^6^A, and inosine; category labels use the colors in C. Green cells have fixed widths and show shared counts; blue and orange bars show covered-reference-only and candidate-only counts on matching logarithmic axes. (C) Reference-matching fraction (reference matches/candidates) versus recall against DRS-covered reference sites (reference matches/covered reference sites). Hollow circles and filled triangles represent Before and After in B–C; arrows in C connect pairs using the same reference denominator. Unlisted covered positions are reference-negative for map-relative metrics. A uses the full DRACH GLORI catalog, whereas B–C use fixed DRS-covered references and Slic-seq alone for inosine, unlike Figure 1G. The all-m^6^A group includes one motif-unclassified original candidate. All rnaModScan predictions use the HEK293T-only model before independent retention rules. Denominators are defined in Supplementary Table S7 and Supplementary Methods S5. Confusion counts, accuracy, and full-catalog non-DRACH overlaps are given in the Figure 4 source data. Supplementary Figures S5 and S6A–B compare m6Anet thresholds with the GLORI and rnaModScan DRACH sets held fixed. Alt text: An overlap diagram compares HeLa DRACH m^6^A sites identified by rnaModScan, GLORI, and m6Anet. Paired Before/After bar graphs and a matching-fraction versus recall plot compare candidates before and after filtering. Filtering greatly reduces non-DRACH m^6^A and inosine candidate counts, increasing their reference-matching fractions while largely preserving covered-reference recall. Category names and colors are matched, with circles for Before and triangles for After.

To characterize the retained candidates, we compared their motif, repeat, and metagene distributions and neighboring inosine scores, incorporating genomic-block sensitivity analyses (Supplementary Methods S8, S9, and S12).

### Final model and practical reporting

The final pooled model was refitted for five epochs, the median number selected during grouped cross-validation, using the same architecture and learning rate (Supplementary Methods S5; Tables S4 and S8–S10). The reporting pipeline provides configurable retention rules for candidates at known modification sites and for threshold-qualified m^6^A candidates within DRACH or the canonical METTL16-associated UAC[m^6^A]GAGAA motif [47]. Auxiliary m^5^C and pseudouridine reporting is described in Supplementary Methods S6 and Tables S11–S12 [48–51]. The known-site and motif rules operate independently of the neural-network classifier (Figure 2A).

At prediction time, the class with the highest softmax score among the m^6^A, inosine, and false-positive classes is selected (argmax; Figure 2B). An original m^6^A or inosine candidate passes the classifier rule only when this class matches its original modification target.

Known-site matching retains cellular RNA candidates even when rejected by the neural network; similarly, enabled motif rules retain eligible original m^6^A candidates. Separate flags identify each retention reason (Figure 2A; Supplementary Table S11). Reported classification and HeLa metrics assess the classifier before these independent rules.

Inference is supported on both central processing units (CPUs) and graphics processing units (GPUs). Optional BAM output sets the target-modification scores at sites rejected by the full reporting pipeline to zero while preserving other calls and base qualities (Supplementary Methods S6).

## Results

### Dorado call reliability depended on modification class and sequence context

To identify modification classes and sequence contexts that would benefit from filtering, we first compared Dorado/modkit calls in cellular RNA and unmodified IVT controls. Candidates required a depth of ≥10, at least three reads called as the target modification, and an AF of ≥0.10; read-level calls used the sample-specific score thresholds estimated by modkit (Supplementary Methods S1). These criteria yielded large candidate sets for all four target modifications in HEK293T and HeLa cellular/IVT RNA (Table 1; Figure 1A–E; Supplementary Table S3).

**Table 1.** Modification-specific candidate counts before context-aware filtering.

| **Sample** | **m<sup>6</sup>A** | **m<sup>5</sup>C** | **Inosine** | **Ψ** |
|---|---|---|---|---|
| HEK293T cellular RNA | 721,322 | 796,530 | 86,298 | 431,193 |
| HEK293T IVT | 553,353 | 964,565 | 56,330 | 436,662 |
| HeLa cellular RNA | 458,479 | 459,402 | 50,062 | 299,844 |
| HeLa IVT | 935,941 | 1,239,255 | 106,132 | 682,269 |

Cellular RNA, RNA extracted from cells; IVT, in vitro-transcribed RNA; m<sup>6</sup>A, *N*<sup>6</sup>-methyladenosine; m<sup>5</sup>C, 5-methylcytosine; Ψ, pseudouridine. The following motif-unclassified m<sup>6</sup>A candidates are included in the totals: HEK293T cellular/IVT, 1/0; HeLa cellular/IVT, 1/1.

m^5^C and pseudouridine showed extensive background calling. IVT candidate counts equaled or exceeded cellular RNA counts for both modifications in both cell lines (Figure 1C and 1E).

Cellular RNA candidate counts also far exceeded the numbers of sites in the corresponding short-read catalogs (Figure 1F–G). Extensive calling in unmodified IVT RNA, together with limited reference-map overlap, indicated a substantial background burden. We therefore restricted m^5^C and pseudouridine reporting to an auxiliary known-site or motif-based function and focused neural network development on m^6^A and inosine (Supplementary Methods S6; Tables S11–S12).

m^6^A showed a strong dependence on sequence context. Total and DRACH candidate counts are summarized in Figure 1A–B. Dorado recovered 81.74% of GLORI DRACH sites covered by at least 10 DRS reads in HEK293T cellular RNA (Table 2). Original DRACH candidates showed substantial GLORI overlap in both cell lines (Figure 1F–G).

**Table 2.** Published modification-site counts and direct RNA sequencing (DRS) coverage in HEK293T cellular RNA. GLORI provides the m^6^A sites; cell-line-specific short-read unions provide the other sites. Full reference catalogs, sites covered by at least 10 original DRS reads, and covered sites meeting all candidate thresholds are shown as distinct counts.

| **Target / motif** | **Reference sites** | **DRS-covered reference sites** | **DRS candidates matching covered sites** |
|---|---|---|---|
| m<sup>6</sup>A | 253,087 | 124,517 | 93,165 |
| m<sup>6</sup>A / DRACH | 195,206 | 99,518 | 81,349 |
| m<sup>5</sup>C | 2,024 | 1,624 | 305 |
| Inosine | 240,833 | 12,594 | 4,066 |
| Ψ | 1,246 | 1,093 | 356 |

By contrast, more than 80% of cellular RNA m^6^A candidates in both cell lines lay outside DRACH, but fewer than 2% of these non-DRACH candidates matched GLORI (Figure 1F–G). Abundant non-DRACH calls in IVT controls further suggested that many such candidates were false positives. Supplementary Table S13 shows the IVT counts and candidate rates relative to depth-eligible positions in each sequence context.

Inosine candidates showed both low reference-map overlap and a repeat distribution that differed from established editing sites. Only 4.71% of HEK293T and 3.06% of HeLa cellular RNA candidates matched the cell-line-specific short-read reference unions (Figure 1F–G).

Because human A-to-I editing sites are concentrated in Alu repeats [31], we examined the Alu association of inosine candidates. Both cellular RNA and IVT candidates were far less associated with Alu than Slic-seq sites were (Supplementary Figure S2A). Supplementary Table S14 presents the counts and background-adjusted summaries. These differences prompted us to include local sequence, repeat, and read features to distinguish supported modification candidates from background calls.

### Context-aware classification distinguished m^6^A and inosine candidates

rnaModScan filters m^6^A and inosine candidates using a joint classifier (Figure 2A). The classifier combines reference-sequence and repeat features with local per-read features over a 19-nucleotide window through separate sequence and read branches, assigning candidates to the m^6^A, inosine, or false-positive class (Figure 2B). Table 3 summarizes the training schemes and corresponding evaluations.

**Table 3.** Training schemes for classification evaluation, HeLa application, and deployment. All schemes use the same classifier architecture. Reported evaluations use the classifier alone, before additional retention rules. The final pooled refit has no independent test score. IVT, in vitro-transcribed.

| **Training scheme** | **Data used to fit weights** | **Evaluation / purpose** | **Reported results** |
|---|---|---|---|
| Grouped five-fold training | Training partitions of labeled HEK293T + HeLa cellular/IVT RNA; overlapping windows grouped | Reserved test groups; validation-selected checkpoint | Figure 3A–D; mean ± sample SD across five test folds |
| HEK293T-only training | HEK293T cellular/IVT RNA; eight-epoch refit after HEK-only validation | HeLa cellular RNA candidates; classifier-only application | Figures 4A–C and 5; Supplementary Table S7 |
| Final pooled refit | All labeled HEK293T + HeLa cellular/IVT RNA records | Distributed practical prediction weights | Five-epoch refit; no independent test score |

Across the five folds, training stopped after 4–14 epochs when validation loss had not improved for three consecutive epochs. The checkpoints with the lowest validation loss occurred at epochs 1–11 (median, 5; Supplementary Figure S3A–E) and were used for test-set evaluation.

Across the five reserved test sets, three-class site classification into m^6^A, inosine, or false-positive classes yielded an overall accuracy of 96.64 ± 0.39% and a macro-F1 score (mean F1 score across the three classes) of 93.88 ± 1.43%. Class-specific one-versus-rest accuracy, precision, recall, and F1 scores are shown in Figure 3A–D. For m^6^A, F1 was 98.54 ± 0.32% within DRACH and 76.94 ± 3.43% outside DRACH (Figure 3D).

Non-DRACH m^6^A candidates had lower recall and F1 scores than DRACH candidates, whereas inosine combined high recall with lower precision (Figure 3B–D). These results show discrimination within the constructed labeled population, with m^6^A outside DRACH remaining the more difficult stratum.

Supplementary Figure S3A–E shows the learning curves, Supplementary Tables S4 and S8 give the fold-level test and validation metrics, and Supplementary Figure S4 and Table S9 report recognition of IVT-negative groups on the validation sets.

### m^6^A filtering retained GLORI-supported sites within and beyond DRACH

We next assessed whether the HEK293T-trained classifier could reduce the HeLa candidate set while preserving GLORI-supported sites. The classifier retained 96.21% of DRACH candidates as m^6^A, compared with 7.15% of non-DRACH candidates; Figure 4A shows DRACH overlaps with the full GLORI catalog, and Figure 4B shows DRS-covered reference overlaps. Among non-DRACH candidates, the GLORI-matching fraction increased from 1.58% to 20.58%. Thus, filtering preferentially removed non-DRACH candidates without a GLORI match.

Supplementary Table S7 separates candidate reduction, preservation of original matches, and recall against DRS-covered GLORI sites.

Filtering improved reference-map F1 chiefly by increasing the fraction of candidates supported by GLORI. Comparisons before and after filtering (Figure 4B) used the same DRS-covered positions and GLORI reference labels; Figure 4C plots reference-matching fraction against covered-reference recall. All-m^6^A F1 increased from 21.14% to 60.95%, with a smaller increase within DRACH and little change in covered-reference recall. Outside DRACH, filtering reduced the candidate count from 375,643 to 26,874 (a 92.85% reduction) while retaining 5,532 of the original 5,927 GLORI matches (93.34%). Recall against the 14,472 DRS-covered GLORI sites decreased from 40.95% to 38.23%, whereas F1 increased from 3.04% to 26.76% (Supplementary Table S7). Accuracy and full confusion counts are provided in Supplementary Methods S5 and the Figure 4 source-data worksheet.

At the m6Anet site-probability threshold of 0.8, rnaModScan retained more GLORI-supported DRACH candidates than m6Anet did (Figure 4A). Because the workflows differed in event-alignment and coverage requirements, this comparison describes their outputs under the specified settings (Supplementary Methods S8). The original m6Anet study recommends a threshold of 0.9 [25]. Comparisons at thresholds of 0.7, 0.8, and 0.9, with the GLORI and rnaModScan DRACH sets held fixed, are provided in Supplementary Figures S5 and S6A–B and Table S15.

### Inosine filtering reduced the candidate burden while preserving Slic-seq overlap

The HEK293T-trained joint classifier retained 8,290 of the 50,062 HeLa cellular RNA inosine candidates originally reported by Dorado/modkit (16.56%). Of the 1,427 original candidates also identified by Slic-seq, 1,425 were retained (99.86%; Supplementary Figure S7), increasing the Slic-seq-matching fraction from 2.85% to 17.19% (Supplementary Table S16). Thus, filtering removed 83.44% of candidates while preserving almost all Slic-seq-supported calls. Using the same DRS-covered positions and Slic-seq reference labels, reference-map F1 increased from 5.22% to 22.05%, whereas recall changed from 30.77% to 30.72% (Figure 4B–C).

Overall inosine recovery remained limited by the upstream candidate-calling step. Among the 4,638 Slic-seq sites covered by at least 10 DRS reads, 1,425 were recovered after filtering (30.72%; Figure 4B). Of the remaining sites, 3,211 were already absent from the original Dorado/modkit candidate set, and only two additional matches were removed by rnaModScan (Figure 4B). The high retention of original matches therefore reflects a small additional loss during filtering. Improving overall recall requires recovery of sites missing from the original candidate set (Supplementary Table S7).

To examine the association between coverage and site overlap, we compared assay-specific coverage distributions using the final reported set of 8,304 inosine sites, which included independent known-site retention. Slic-seq sites shared with this set had higher per-site mean coverage across available replicates than nonshared Slic-seq sites (medians, 41 and 15 reads, respectively; Holm-adjusted P = 2.86 × 10^−180^). Within the final rnaModScan set, Slic-seq-matching sites also had higher DRS depths than nonmatching sites (medians, 31 and 25 reads, respectively; Holm-adjusted P = 5.08 × 10^−7^; Supplementary Figure S8). These associations were consistent with coverage contributing to differences in site detection.

### Sequence motifs and transcript distributions of retained candidates

The overall DRACH fraction increased from 18.07% before filtering to 74.78% afterward, approaching the 78.37% in GLORI (Figure 5A). Many retained non-DRACH candidates had sequences close to the canonical motif (Supplementary Figure S9A–D). The central 5-mer differed from an allowed DRACH sequence by one substitution at 66.31% of GLORI non-DRACH sites and 78.04% of rnaModScan-retained non-DRACH sites (Supplementary Figure S10; Tables S17–S18).

**Figure 5.**
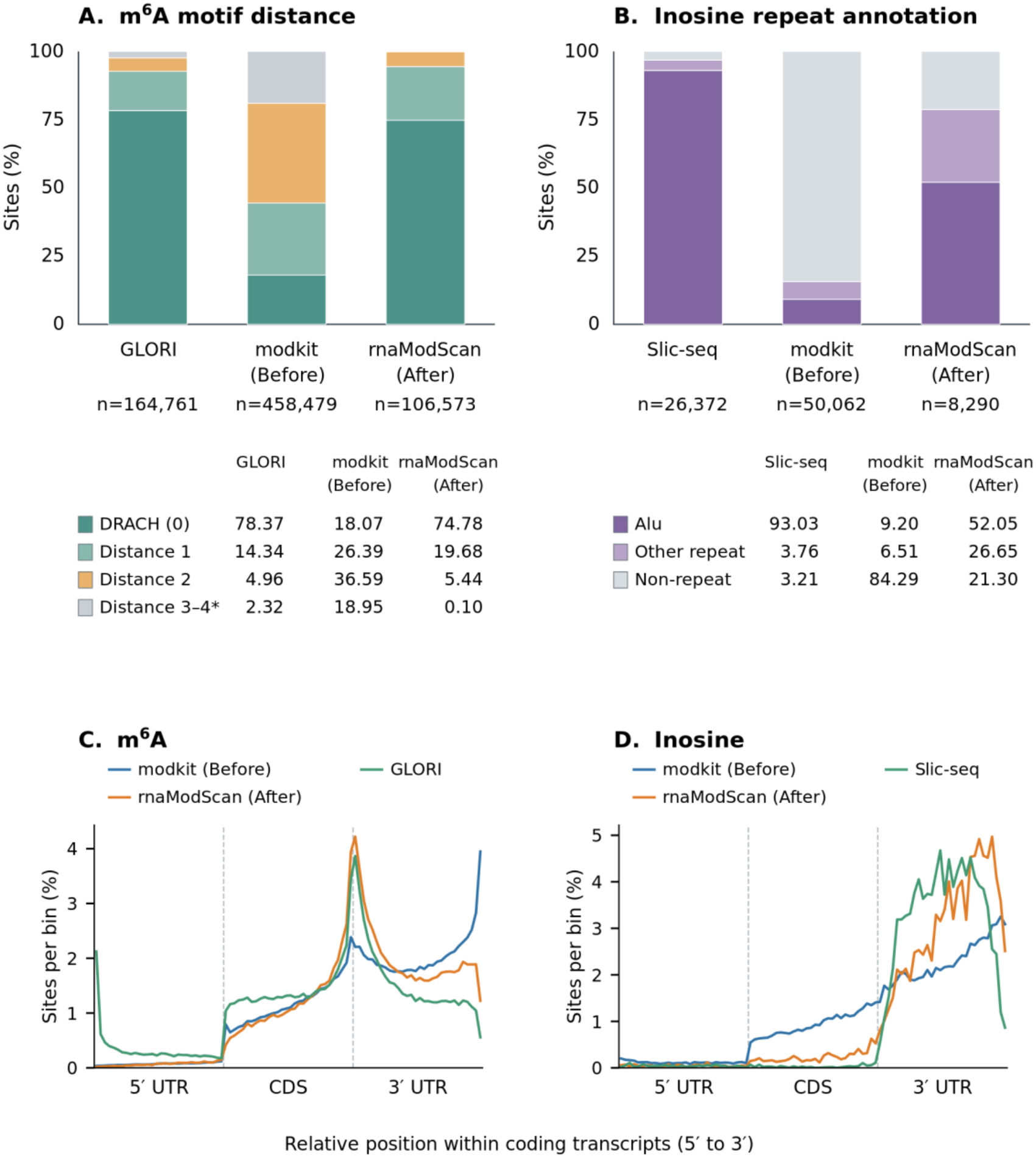
Motif, repeat, and metagene distributions in HeLa cellular RNA. (A) Minimum DRACH distance for m^6^A sites in GLORI (n = 164,761), modkit (Before; n = 458,479), and rnaModScan (After; n = 106,573). The starred distance 3–4 bin also includes 46 distance-5 contexts and one indeterminate 5-mer from the original modkit set. Supplementary Table S18 summarizes the non-DRACH subsets. (B) Exclusive Alu, other-repeat, and non-repeat fractions for inosine sites in Slic-seq (n = 26,372), modkit (Before; n = 50,062), and rnaModScan (After; n = 8,290); Alu takes precedence. Metagene profiles compare modkit (Before), rnaModScan (After), and the short-read reference for (C) all m^6^A, including DRACH (GLORI), and (D) inosine (Slic-seq). Only exonic sites in protein-coding transcripts with both untranslated regions (UTRs) and a coding sequence (CDS) are included. Each site’s unit weight is shared equally among compatible transcripts. The three segments have equal normalized widths, and each curve sums to 100% across 90 bins. Plotted sites, in before/after/reference order: m^6^A, 414,122, 94,939, and 122,104; inosine, 44,616, 6,276, and 9,062. Full denominators and exclusions are in the Figure 5 worksheet; annotation is described in Supplementary Methods S9. Classifier predictions precede independent known-site and motif retention. Alt text: Stacked bars compare m^6^A motif proximity and inosine repeat composition before and after filtering with the respective reference maps. Metagene curves show site distributions across the normalized 5′ untranslated region (UTR), coding sequence (CDS), and 3′ UTR. Retained candidates have motif, repeat, and positional distributions closer to the reference profiles.

The motif analysis also identified a context missed by the classifier. The canonical METTL16-associated UAC[m^6^A]GAGAA motif [47] occurred at 11 original non-DRACH Dorado/modkit candidates and 16 sites in the full GLORI catalog, but none of the original motif-matching candidates was retained by the classifier alone (Supplementary Table S19).

For inosine, filtering increased Alu and overall repeat association and reduced the non-repeat fraction (Figure 5B; Supplementary Table S20). Alu-associated sites accounted for 52.05% of retained candidates, compared with 93.03% in Slic-seq. Supplementary Figures S11A–B, S12A, and S13 and Tables S20–S22 detail the repeat-family and transcript-region distributions.

We performed metagene analysis of sites within protein-coding transcript exons, comparing m^6^A distributions before and after filtering with those in GLORI. For all m^6^A sites, including DRACH, filtering sharpened the peak near the coding sequence (CDS) end and adjacent 3′ untranslated region (UTR), bringing the positional profile closer to that of GLORI (Figure 5C). Across the 90 normalized metagene bins, Pearson’s correlation coefficient with GLORI increased from 0.680 before filtering to 0.905 afterward (Supplementary Figure S14A–B).

In the inosine metagene analysis, sites within protein-coding transcript exons became concentrated mainly in the 3′ UTR after filtering, more closely resembling the Slic-seq profile (Figure 5D). Across the 90 normalized metagene bins, Pearson’s correlation coefficient with Slic-seq increased from 0.804 before filtering to 0.912 afterward (Supplementary Figure S14C–D). Overall, inosine filtering preserved Slic-seq overlap while shifting repeat and positional distributions toward the reference map.

### Neighboring read features distinguished retained and rejected candidates

To examine whether local read signals differed between retained and rejected candidates, we compared site-level summaries of neighboring features in HeLa cellular RNA. Inosine scores were averaged across reads and neighboring reference-A positions, excluding the candidate base (Supplementary Methods S10 and S12). Retained inosine candidates had higher neighboring inosine scores than rejected candidates (medians, 0.0627 and 0.0355, respectively; Cliff’s δ = 0.341; Supplementary Figure S15D). Other neighboring read features did not show a consistent direction of difference between retained and rejected candidates across targets. Further comparisons of neighboring base qualities, mismatches, and modification scores are shown in Supplementary Figures S15–S17 and Tables S23–S25.

### Input replacement revealed dependence on central scores and local context

We used input replacement to assess which features influenced the fitted classifier. Replacing the reference window reduced non-DRACH m^6^A F1 by 40.03 ± 0.57 percentage points and inosine F1 by 12.38 ± 0.88 percentage points (mean ± SD across three random replacement draws; Supplementary Figure S18C–D). Replacing repeat flags reduced inosine F1 by 7.49 ± 0.07 percentage points. Neighboring modification-score replacement caused smaller F1 reductions for both targets, and basecall-quality replacement had little effect under the tested replacements.

The modification scores at the candidate base were also critical, especially for inosine. Replacing all eight central scores reduced DRACH m^6^A, non-DRACH m^6^A, and inosine F1 by 27.42 ± 0.04, 19.03 ± 0.05, and 86.24 ± 0.48 percentage points, respectively (Supplementary Figure S19B–D; Table S26). Thus, although central modification scores were important, the classifier also used neighboring scores together with target-specific sequence and repeat context in its predictions.

### Practical reporting and CPU execution

For practical reporting, rnaModScan combines classifier decisions with configurable known-site and motif retention rules. Auxiliary reporting for m^5^C and pseudouridine, which bypasses neural network classification, retained approximately 2,800 m^5^C and 960 pseudouridine candidates in HEK293T RNA, and 2,200 m^5^C and 870 pseudouridine candidates in HeLa RNA. Known-site matches accounted for 77.6–87.6% of retained m^5^C candidates and 98.4–99.0% of retained pseudouridine candidates across the two cell lines (Supplementary Table S27).

Inference can run on CPUs or GPUs, and optional BAM export applies the final site decisions to modification scores. CPU inference processed all 507,501 prepared HeLa adenine sites in 26.28 min, compared with 22.73 min on the GPU. The feature extraction and indexing stage took 83.89 min and was the longest measured stage, indicating that inference was not the main computational bottleneck. Stage timings, memory use, and computational environments are detailed in Supplementary Methods S7 and Tables S28–S29.

## Discussion

### Biological interpretation and detection limits

rnaModScan reduces Dorado/modkit candidate sets while preserving most of the previously detected reference-supported sites. Strong DRACH recovery and extensive m^6^A and pseudouridine backgrounds qualitatively agree with the earlier RNA004 benchmark [4]. For m^5^C and pseudouridine, cellular RNA candidate counts substantially exceeded the numbers of sites in the corresponding short-read maps, and IVT candidate counts were comparable or higher. Distinguishing genuine m^5^C and pseudouridine sites therefore remains difficult without known-site evidence or a recognition motif, motivating our focus on m^6^A and inosine. Grouped five-fold testing separated reference-supported m^6^A and inosine sites from predominantly IVT-derived background. The lower F1 scores outside DRACH identified a persistent challenge within the constructed labeled population, whereas inosine showed high recall but lower precision (Figure 3B–D). The HeLa application assessed whether this discrimination supported filtering of broader cellular RNA candidate sets.

Enrichment of GLORI-supported non-DRACH candidates argues against excluding all sites outside the canonical motif. For non-DRACH candidates in HeLa, the reference-matching fraction increased from 1.58% to 20.58% but remained below 63.60% for retained DRACH candidates (Supplementary Table S7; Figure 4B–C). The central 5-mers of most retained non-DRACH m^6^A candidates differed from an allowed DRACH sequence by one substitution, consistent with reported METTL3-dependent methylation at near-canonical sites [30] (Supplementary Figure S10; Table S18). Filtering also sharpened the peak near the CDS end and adjacent 3′ UTR in the metagene profile of all m^6^A sites within protein-coding transcript exons, bringing it closer to the GLORI profile (Figure 5C; Supplementary Figure S14A–B).

Although mRNA m6A sites matching the canonical METTL16-associated motif are rare, they illustrate the value of auxiliary motif retention. It recognizes structured substrates with sequence requirements distinct from DRACH [47, 52].

The classifier rejected candidates matching its canonical motif, potentially reflecting underrepresentation in the training data. When enabled, the independent motif rule preserves these candidates if they satisfy the initial selection criteria. Expanding the training data to include well-supported methylation contexts beyond METTL3 may improve recognition of these sites. Analysis of non-polyadenylated substrates such as U6 snRNA would additionally require a library preparation that captures these RNAs, which are not targeted by the poly(A)-based DRS workflow used in this study.

In one transcriptome-wide survey, Alu repeats accounted for 92% of known human A-to-I editing sites [31]. This distribution provides a biological expectation for candidate sets, although Alu overlap alone cannot establish editing at an individual site. The retained inosine candidates showed greater Alu association and, within protein-coding transcript exons, greater 3′ UTR enrichment, approaching the Slic-seq distributions (Figure 5B and 5D; Supplementary Figure S14C–D).

Most DRS-covered Slic-seq sites missing after filtering were already absent from the original Dorado/modkit candidate set, and the classifier removed only two additional matches (Figure 4B; Supplementary Table S7). Thus, under the tested RNA004/Dorado settings, recovery was limited mainly by upstream candidate detection. The reciprocal coverage analysis showed higher assay-specific coverage at shared sites than at nonshared sites (Supplementary Figure S8), consistent with a contribution from sequencing depth. Additional DRS reads may therefore allow some currently missed sites to satisfy the initial candidate-selection criteria by providing more observations of modified molecules.

Isolated CDS editing sites may be particularly difficult to identify because they can lack both repeat-associated context and neighboring editing signals common in Alu-associated clusters [31]. Of the 20 Slic-seq sites assigned to CDS by every overlapping same-strand isoform, nine matched RMBase-cataloged sites. Six of the 20 sites had DRS depth ≥10, but none entered the original modkit candidate set, indicating that their loss occurred before classifier filtering. The larger modkit and rnaModScan CDS sets lacked RMBase matches under the same annotation criterion (Supplementary Figure S12B). These findings highlight the difficulty of recovering CDS edits and distinguishing them from background. Database support or independent validation should guide their prioritization.

### Sequence and signal context

The sequence branch learns local preferences from overlapping reference 3-mers and repeat-presence flags, whereas the read branch combines all eight Dorado modification-score channels with basecall and alignment information across 19-nucleotide windows in each read (Figure 2B; Supplementary Figure S1). RNA004 pore models describe nine-base sequence contexts [22], and modifications can affect neighboring scores across modification types [1, 28]. The neighboring-score comparisons in Supplementary Figures S15–S17 illustrate the local information supplied to the classifier. We therefore hypothesized that jointly modeling all eight scores could capture departures from the unmodified signal state even when an individual score does not correctly identify the underlying modification. Their magnitudes and spatial patterns retain information lost in thresholded AF summaries. To simplify input preparation and limit computational costs, we chose not to incorporate predicted RNA secondary structure.

Input replacement showed that the fitted classifier depended on the central modification scores and used contextual features differently for the two targets. Non-DRACH m^6^A classification was particularly sensitive to reference-sequence replacement. This sequence dependence is consistent with the predominance of DRACH and near-DRACH motifs among reference-supported m^6^A sites (Supplementary Figure S10). The larger effect of replacing repeat information on inosine classification may reflect the double-stranded RNA substrates formed by inverted repeats, including Alu [31]. Replacing neighboring modification scores had smaller effects for both targets; the higher neighboring inosine scores in retained candidates may capture the clustered editing context of such regions (Supplementary Figure S15D). Basecall-quality replacement had little effect under the tested conditions (Supplementary Figures S18C–D and S19B–D). These perturbations assess dependence of the fixed classifier, not performance after retraining without each feature.

### Reference maps and practical use

Although GLORI and Slic-seq provide orthogonal evidence, sites not listed in these reference maps are not necessarily unmodified. The reference-matching fraction and recall against DRS-covered reference sites distinguish candidate enrichment from reference-site recovery. Because map-relative accuracy is dominated by the many reference-negative positions, it should be interpreted cautiously (Figure 4B–C; Supplementary Methods S5). Motif and repeat shifts reflect the inputs used by the classifier and provide descriptive support rather than independent chemical validation.

rnaModScan substantially reduced the candidate burden while preserving most original reference matches, including thousands of GLORI-supported non-DRACH m^6^A sites. The retained m^6^A and inosine candidates also showed motif, repeat, and transcript-position distributions that more closely resembled those in the orthogonal short-read maps generated by GLORI and Slic-seq. Complementing Dorado-based RNA004 analysis with rnaModScan therefore provides a practical approach for prioritizing transcriptome-wide m^6^A and inosine candidates without requiring a new matched IVT control for each sample.

## Supplementary data

Supplementary Methods S1–S12, Figures S1–S19, Tables S1–S29, and numerical source data accompany this article. The sequence motifs and criteria used for candidate retention are described in Supplementary Methods S6.

## Declarations

### Data availability

The RNA004 cellular and IVT RNA datasets are available from the European Nucleotide Archive under study accession PRJEB80229 (https://www.ebi.ac.uk/ena/browser/view/PRJEB80229; accessed 10 November 2026).

Associated run records include ERR13767654 (HeLa cellular RNA), ERR13767655 (HeLa IVT), and ERR13767653 (HEK293T IVT). Experimental site maps are associated with GSE210563 (GLORI) [11], GSE169710 (Slic-seq) [7], GSE242724 (m^5^C-TAC-seq) [43], GSE179798 (BID-seq) [44], GSE212210 (PRAISE) [45], and GSE241849 (BACS) [42]. RMBase 3.0 supplied additional published-site annotations [41]. Supplementary Table S2 lists the data sources. Sequence analyses used GRCh38 and GENCODE v44.

Main_Figure_Table_Data.xlsx and Supplementary_Figure_Table_Data.xlsx contain the numerical source data for the figures and tables.

### Code availability

The source code used for the analyses (commit 257610dae09d77a6d6f18527d796ffb964424823) and final reporting (commit 74c2d93a7d4dd4f3139f3fe38a355e6c17d9f5bb) is distributed under the MIT License. The software includes the HEK293T-only evaluation checkpoint and configuration, the separate pooled deployment model, and prepared human prediction references with their provenance. The README identifies the two model roles and gives installation, Docker build, and prediction instructions. Third-party reference data retain their original source terms and attribution.

rnaModScan is publicly available at https://github.com/uedaLabR/rnaModScan and archived in Zenodo (https://doi.org/10.5281/zenodo.24546829).

### Authors’ contributions

H.U., G.N., H.A., and A.K. conceived the study and interpreted the results. H.U. and A.K. drafted and revised the manuscript. G.N. and H.A. reviewed the manuscript. H.U. implemented the software and performed validation and computational performance analyses.

## Acknowledgements

The authors thank the members of the Department of Molecular Oncology, Chiba University, for helpful discussions and comments on this work. They also thank Ryo Noguchi and Tsutomu Suzuki (Department of Chemistry and Biotechnology, Graduate School of Engineering, The University of Tokyo, Tokyo, Japan) and Takeshi Chujo (Faculty of Life Sciences, Kumamoto University, Kumamoto, Japan) for helpful discussions and comments.

OpenAI Codex and ChatGPT were used for document translation, language editing, consistency checks, and reference verification. The authors designed and implemented rnaModScan with AI assistance for selected subroutines and test code. The authors are responsible for the manuscript, software, and results. Further details are provided in the supplementary materials.

## Licensing

Article license: Creative Commons Attribution 4.0 International (CC BY 4.0). Software license: MIT. These licenses apply to the manuscript and software, respectively.

## Key Points

- Comparisons of cellular and in vitro-transcribed (IVT) RNA reveal extensive background modification calls, particularly for m^5^C, pseudouridine, inosine, and non-DRACH m^6^A.
- rnaModScan is a deep learning filter that jointly models Dorado scores for all eight modification types and local sequence context, with repeat presence and per-read basecalling and alignment features from a 19-nucleotide window, to classify candidate sites as m^6^A, inosine, or false positives.
- In HeLa cellular RNA, non-DRACH m^6^A filtering removes 92.85% of Dorado/modkit candidates while retaining 93.34% of those matching GLORI-listed sites.
- Inosine filtering removes 83.44% of the original HeLa Dorado/modkit candidates while preserving 99.86% of their Slic-seq matches.
- The workflow supports CPU/GPU inference, known-site and motif retention, and optional filtered BAM output without requiring a new matched IVT control for each analyzed sample.

## Author biographies

Hiroki Ueda is affiliated with Chiba University’s Department of Molecular Oncology and Health and Disease Omics Center, and The University of Tokyo’s Division of Advanced Data Science.

Genta Nagae is affiliated with the Genome Science & Medicine Laboratory, The University of Tokyo, and the Laboratory of Molecular Pathology, University of Tsukuba.

Hiroyuki Aburatani is affiliated with the Genome Science & Medicine Laboratory, Research Center for Advanced Science and Technology, The University of Tokyo, Tokyo, Japan.

Atsushi Kaneda is affiliated with Chiba University’s Department of Molecular Oncology and Health and Disease Omics Center.

