## Supplementary material for "rnaModScan: context-aware deep learning-based filtering of nanopore m^6^A and inosine calls": Supplimantal_material1

Supplementary Methods S1–S12; Figures S1–S19; Tables S1–S29. References use the numbering in the main manuscript.

#### Index to numerical tables

In this index, Main denotes Main_Figure_Table_Data.xlsx and Supplementary denotes Supplementary_Figure_Table_Data.xlsx. Tables S1–S2, S4, S7, S11–S12 and S27 are included directly in this document. Figure data are provided in worksheets Fig 1–5 and S Fig 1–19. Table S3 is the Fig 1 worksheet in Main; Tables S11–S12, S19 and S27 use the correspondingly numbered S Table worksheets in Supplementary.

| Table | Contents | Source worksheet |
| --- | --- | --- |
| Table 1 | Modification-specific candidate counts | Main / Table 1 |
| Table 2 | Recovery of covered published sites in HEK293T cellular RNA | Main / Table 2 |
| Table 3 | Models used for evaluation and deployment | Main / Table 3 |
| Table S1 | Input BAM record counts | This document; Main / S Table 1 |
| Table S2 | Published datasets and their roles | This document |
| Table S3 | Figure 1 candidate counts and published-map overlaps | Main / Fig 1 |
| Table S4 | Cross-validation sizes and selected checkpoints | Supplementary / S Table 4 |
| Table S5 | Read-feature channels and numerical encoding | Supplementary / S Table 5 |
| Table S6 | rnaModScan architecture and trainable parameters | Supplementary / S Table 6 |
| Table S7 | HeLa candidate reduction and reference-site recovery | Main / S Table 7 |
| Table S8 | Classification metrics across five validation folds | Supplementary / S Table 8 |
| Table S9 | False-positive-label origins and recognition | Supplementary / S Table 9 |
| Table S10 | Classification metric definitions | Supplementary / S Table 10 |
| Table S11 | Output flags and illustrative retention outcomes | Supplementary / S Table 11 |
| Table S12 | Threshold-qualified motif matches in HEK293T and HeLa | Supplementary / S Table 12 |
| Table S13 | $m^6A$ candidate fractions by motif and sample | Supplementary / S Table 13 |

| Table | Contents | Source worksheet |
| --- | --- | --- |
| Table S14 | Alu localization relative to callable-A backgrounds | Supplementary / S Table 14 |
| Table S15 | HeLa DRACH comparisons: m6Anet thresholds and scopes | Supplementary / S Table 15 |
| Table S16 | HeLa Slic-seq overlap and reference-site recovery | Supplementary / S Table 16 |
| Table S17 | HeLa non-DRACH sequence composition and DRACH distance | Supplementary / S Table 17 |
| Table S18 | HeLa non-DRACH distance to the DRACH consensus | Supplementary / S Table 18 |
| Table S19 | METTL16-associated motif counts in HeLa non-DRACH $m^6A$ | Supplementary / S Table 19 |
| Table S20 | HeLa inosine repeat localization and composition | Supplementary / S Table 20 |
| Table S21 | HeLa inosine composition by genic region | Supplementary / S Table 21 |
| Table S22 | Alu localization within each genic-region category | Supplementary / S Table 22 |
| Table S23 | Post hoc tests of neighboring inosine scores | Supplementary / S Table 23 |
| Table S24 | Neighboring read-feature distributions in HeLa | Supplementary / S Table 24 |
| Table S25 | Eight neighboring modification-score channels | Supplementary / S Table 25 |
| Table S26 | Frozen-model F1 changes after input replacement | Supplementary / S Table 26 |
| Table S27 | Auxiliary known-site/motif output counts in HEK293T and HeLa cellular RNA | Supplementary / S Table 27 |
| Table S28 | Computing environment and execution resources | Supplementary / S Table 28 |
| Table S29 | HeLa CPU/GPU runtime and memory use | Supplementary / S Table 29 |

#### Supplementary Table S1. Read records in the four input BAM datasets.

| Dataset | BAM read records | Primary mapped | Unmapped | Primary mapped (%) |
| --- | --- | --- | --- | --- |
| HEK293T Cellular RNA | 7,991,053 | 7,889,114 | 101,939 | 98.72 |
| HEK293T IVT | 10,674,766 | 9,876,236 | 798,530 | 92.52 |
| HeLa Cellular RNA | 5,896,629 | 5,843,063 | 53,566 | 99.09 |
| HeLa IVT | 20,641,441 | 19,049,051 | 1,592,390 | 92.29 |

Counts include primary mapped and unmapped BAM records and exclude secondary/supplementary alignments. Mapped percentages use all primary mapped and unmapped records as the denominator. Counts were recovered from Dorado logs and checked against BAM indexes. Because Dorado can split an original POD5 read, the reported counts are BAM record counts rather than counts of unique original RNA molecules. All samples used GRCh38, Dorado 2.1.2, minimap2 2.31-r1302 and GENCODE v44 junction guidance.

#### Supplementary Table S2. Data sources, cell-line scopes and uses.

| Source / target | Cell-line scope used | Public record / citation | Role in this study |
|---|---|---|---|
| RNA004 cellular/IVT DRS | HEK293T; HeLa | ENA PRJEB80229 [4] | Input reads for training, background characterization and HeLa analysis |
| GLORI / $m^6A$ | HEK293T; HeLa | GEO GSE210563 [11] | Positive-site labels, baseline overlap and HeLa $m^6A$ comparisons |
| Slic-seq / inosine | HEK293T; HeLa | GEO GSE169710 [7] | Positive-site labels, baseline overlap and the HeLa inosine comparison |
| BACS / inosine and Ψ | HeLa | GEO GSE241849 [42] | Additional inosine labels; Ψ baseline and known-site reporting |
| $m^5C$-TAC-seq / $m^5C$ | HEK293T; HeLa | GEO GSE242724 [43] | $m^5C$ baseline comparisons and known-site reporting |
| BID-seq / Ψ | HEK293T; HeLa | GEO GSE179798 [44] | Ψ baseline comparisons and known-site reporting |
| PRAISE / Ψ | HEK293T | GEO GSE212210 [45] | Additional Ψ sites for baseline comparison and known-site reporting |
| RMBase 3.0 / applicable modifications | Applicable human cell/modification scopes | RMBase v3.0 [41] bioinformaticsscience.cn/rmbase/ | Additional positive-site annotations and known-site retention |

Accessions identify the public source studies. Published site lists were matched by cell line and modification as described in S1; the HeLa inosine performance comparison uses Slic-seq alone. Additional Nanopore-derived PUS7 annotations are prediction-only known-site evidence and are excluded from the baseline short-read unions. GRCh38/hg38 and GENCODE v44 provide the genome and transcript annotations.

ENA PRJEB80229: https://www.ebi.ac.uk/ena/browser/view/PRJEB80229

GEO series: https://www.ncbi.nlm.nih.gov/geo/

#### Supplementary Table S11. Output flags and candidate-retention rules. Cellular RNA denotes RNA extracted from HEK293T or HeLa cells.

##### A. Columns appended to filtered bedMethyl output.

| Field | Values | Meaning |
| --- | --- | --- |
| flag_db | 0 / 1 | In cellular RNA, 1 indicates an applicable RMBase match at the same site, strand and modification. |
| flag_short_read | 0 / 1 | In cellular RNA, 1 indicates an applicable experimental-map match. This flag also includes published Nanopore-derived PUS7 annotations. |
| flag_nn | 0 / 1 | 1 when the highest-scoring neural network class matches the candidate’s original target ($m^6A$ or inosine). |
| motif_keep | 0 / 1 / 2 / 3 / 4 / 5 / 6 | 0: no active motif retention; 1: $m^6A$ DRACH; 2: $m^6A$ canonical METTL16 UAC[$m^6A$]GAGAA; 3: $m^5C$ NSUN6-associated [$m^5C$]UCCA [48]; 4: $m^5C$ NSUN2-associated [$m^5C$]NGGG [49]; 5: Ψ TRUB1-associated GU[Ψ]CNANNC [50]; 6: Ψ PUS7-associated UG[Ψ]AR [51]; Only enabled rules matching the original target can retain a candidate meeting the applicable motif-retention thresholds; motif matching does not establish modification. |
| filter_pass | 0 / 1 | 1 when any applicable retention condition is active. Filtered BED exports contain only filter_pass=1 rows. |

#### B. Illustrative cellular RNA candidate outcomes after route-specific thresholds (Table S11, continued; not biological results).

| Reason | flag_db | flag_short_read | flag_nn | motif_keep | filter_pass | BED export |
| --- | --- | --- | --- | --- | --- | --- |
| Classifier only | 0 | 0 | 1 | 0 | 1 | Retained |
| RMBase only | 1 | 0 | 0 | 0 | 1 | Retained |
| Map only | 0 | 1 | 0 | 0 | 1 | Retained |
| DRACH only | 0 | 0 | 0 | 1 | 1 | Retained |
| METTL16 only | 0 | 0 | 0 | 2 | 1 | Retained |
| $m^5C$ NSUN6 motif only | 0 | 0 | 0 | 3 | 1 | Retained |
| $m^5C$ NSUN2-associated motif only | 0 | 0 | 0 | 4 | 1 | Retained |
| Ψ TRUB1 motif only | 0 | 0 | 0 | 5 | 1 | Retained |
| Ψ PUS7 motif only | 0 | 0 | 0 | 6 | 1 | Retained |
| Several routes | 1 | 1 | 1 | 1 | 1 | Retained |
| No active route | 0 | 0 | 0 | 0 | 0 | Not exported |

The five columns are appended after all original bedMethyl columns, which retain their order and values. For a standard 18-column input, the five appended fields occupy columns 19–23; additional original columns, if present, remain before them.

For original threshold-qualified candidates, filter_pass = flag_db OR flag_short_read OR flag_nn OR (motif_keep > 0). The conditions are independent and several may be active simultaneously. Motif codes identify the enabled matching rule; they are labels, not counts or bitmasks. Known-site retention uses the original candidate thresholds (depth ≥10, at least three target-modified reads and AF ≥0.10). For $m^5C$ and pseudouridine, motif-based retention instead defaults to depth ≥20 and AF ≥0.40, retaining the original minimum modified-read criterion. $m^6A$ and inosine thresholds are unchanged.

A zero flag means that no corresponding retention condition is active; the zero value can reflect absent evidence, unavailable references, a disabled rule or failure to meet the applicable retention route’s thresholds. A zero flag does not establish that a site is chemically unmodified. Database/map flags are zero for IVT. $m^5C$ and pseudouridine have flag_nn=0 but may pass enabled motif rules (codes 3–6). Motif rules apply to both cellular-RNA and IVT candidates, independently of the database/map rules that apply only to cellular RNA. Candidates below the stricter $m^5C$/pseudouridine motif thresholds remain in the decision audits with auxiliary_motif_eligible=0 and inactive motif flags, while known-site retention remains available at the original thresholds. Source overlap annotations are retained.

The example rows are illustrative cellular RNA outcomes, not measured biological results. Detailed TSV decision tables retain separate binary flag_drach, flag_mettl16, flag_nsun6, flag_nsun2, flag_trub1 and flag_pus7 fields, together with class scores and audit metadata. Comment headers in filtered BED files explain the appended fields; rejected rows are absent from these BED files and remain in the decision audit tables. No new sites or missing target rows are generated.

#### Supplementary Table S12. Threshold-qualified motif matches in HEK293T and HeLa cellular RNA.

The first pair of count columns retains the original Dorado/modkit candidate scope: depth ≥10, at least three target-modified reads and AF ≥0.10. The second pair counts $m^5C$ and pseudouridine motif matches at the stricter motif-retention defaults, depth ≥20 and AF ≥0.40, with the same minimum modified-read criterion. Dashes in the stricter-threshold columns for $m^6A$ mean not applicable because $m^6A$ motif thresholds are unchanged. Known-site overlaps are included. Each strand-specific position is counted once per target and motif. Motifs use strand-oriented reference sequence; unknown or boundary-padded bases are excluded. The reported values are motif-matching candidate counts, not final output totals or confirmed modification counts.

| Code | Target | RNA motif | HEK293T depth ≥10 AF ≥0.10 | HeLa depth ≥10 AF ≥0.10 | HEK293T depth ≥20 AF ≥0.40 | HeLa depth ≥20 AF ≥0.40 | Source |
| --- | --- | --- | --- | --- | --- | --- | --- |
| 1 | $m^6A$ | DR[$m^6A$]CH | 124651 | 82835 | — | — | [29] |
| 2 | $m^6A$ | UAC[$m^6A$]GAGAA | 14 | 11 | — | — | [47, 52] |
| 3 | $m^5C$ | [$m^5C$]UCCA | 5933 | 3323 | 255 | 83 | [48] |
| 4 | $m^5C$ | [$m^5C$]NGGG | 21187 | 11476 | 380 | 217 | [49] |
| 5 | Ψ | GU[Ψ]CNANNC | 144 | 101 | 47 | 41 | [50] |
| 6 | Ψ | UG[Ψ]AR | 239 | 162 | 11 | 14 | [51] |

Motif definitions, target positions, configuration keys and primary sources are given in Table S11 and Supplementary Methods S6. Source counts, input totals and file hashes are in the S Table 12 worksheet. Codes 1–6 identify DRACH, METTL16, NSUN6-associated, NSUN2-associated, TRUB1-associated and PUS7-associated motifs, respectively.

#### Supplementary Table S27. Auxiliary final-output candidate counts in HEK293T and HeLa cellular RNA.

Known-site candidates match an applicable RMBase entry or experimental map and meet the original depth ≥10, at least three target-modified reads and AF ≥0.10 thresholds. Motif candidates match enabled NSUN6/NSUN2-associated $m^5C$ or TRUB1/PUS7-associated pseudouridine motifs and meet depth ≥20 and AF ≥0.40. Matching uses the same chromosome, position, strand and modification, with duplicate coordinates collapsed within each target.

| Cell | Target | Original candidates | Known-site | Motif | Both | Retained union |
| --- | --- | --- | --- | --- | --- | --- |
| HEK293T | $m^5C$ | 796530 | 2156 | 635 | 14 | 2777 |
| HEK293T | Ψ | 431193 | 949 | 58 | 43 | 964 |
| HeLa | $m^5C$ | 459402 | 1935 | 300 | 25 | 2210 |
| HeLa | Ψ | 299844 | 857 | 55 | 46 | 866 |

Both denotes the intersection of the known-site and motif sets. Retained union = known-site + motif − both, counting each candidate once. All applicable default reporting rules are enabled; neither target uses neural-network classification. Source candidate counts, reference provenance and file hashes are provided in the S Table 27 worksheet.

### Supplementary Methods S1

#### Inputs, modification calling and candidate definitions

Analyses used aligned RNA004 DRS reads and modkit bedMethyl summaries for the HEK293T and HeLa cellular-RNA and IVT datasets. Site coordinates were strand-specific, zero-based, half-open single-nucleotide intervals on GRCh38; alternative and random contigs were retained. Dataset sizes are given in Supplementary Table S1, and data sources and cell-line scopes in Table S2. Cellular RNA denotes RNA extracted from HEK293T or HeLa cells, in contrast to the synthetic IVT controls. In the source files, HEK293T_WT, HeLa_WT and WT denote cellular-RNA samples; WT does not indicate a genotype comparison.

All four BAM headers identify Dorado 2.1.2+8b8fc5d, rna004_sup@v6.0.0, and the modification models m5C_2OmeC@v1, inosine_m6A_2OmeA@v1, pseU_2OmeU@v1 and 2OmeG@v1. Reads were aligned with integrated minimap2 2.31-r1302 against GRCh38/hg38 with GENCODE v44 junctions. All 455 BAM contig lengths matched the genome FASTA index. Pileup used modkit 0.6.4.

#### Recorded commands

POD5_DIR, MODEL_DIR, INPUT.bam and OUTPUT.bed denote sample-specific paths.

```
dorado basecaller \
  "sup@v6.0.0,m5C_2OmeC,inosine_m6A_2OmeA,pseU_2OmeU,2OmeG" \
  POD5_DIR --models-directory MODEL_DIR \
  --device cuda:all --estimate-poly-a
```

```
dorado aligner GRCH38.mmi INPUT.bam \
  --mm2-opts "-x splice --junc-bed gencode.v44.junction.bed"
```

```
modkit pileup INPUT.bam OUTPUT.bed \
  --ref /share/reference/hg38.fa --threads 8 \
  --log-filepath pileup.log
```

modkit estimated sample-specific, 10th-percentile score cutoffs. The A/C/G/T cutoffs were 0.592/0.604/0.732/0.619 for HEK293T cellular RNA; 0.564/0.549/0.705/0.564 for HEK293T IVT; 0.611/0.650/0.775/0.643 for HeLa cellular RNA; and 0.545/0.521/0.650/0.541 for HeLa IVT. Values are shown to three significant digits for display; the original full-precision cutoffs were retained. At each read/base, the most probable state among the canonical base and its modification alternatives was selected. The probability of this winning state was compared with the cutoff for the associated canonical base. A target-modified read required that target to win and pass this filter; below-cutoff observations contributed to N_fail rather than N_mod. $m^6A$, inosine and 2′-*O*-methyladenosine used the same A cutoff in a given sample, with no target-specific override in the recorded commands.

#### Candidate thresholds and AF

Candidates required depth D $\geq 10$, at least three target-modified reads and modification-call fraction AF $\geq 0.10$. Counts were taken from the strand-specific extended bedMethyl output of modkit 0.6.4 [40]. Following its field definitions, N_mod counts calls accepted as the target modification; N_canonical counts accepted unmodified calls; and N_other_mod counts accepted calls to another modification of the same canonical base. Their sum, N_valid_cov, is the confidence-passing coverage. N_fail counts modification-state calls below the probability threshold; N_diff counts observations of a nucleotide other than the canonical base associated with the reported modification; and N_nocall counts observations of that canonical base without a modification-state call. N_delete counts deletions at the position. We defined D = N_valid_cov + N_fail + N_diff + N_nocall and AF = N_mod/D. Thus D includes confidence failures, different-base observations and no-calls, but excludes deletions and reference skips. The alternative fraction N_mod/N_valid_cov (bedMethyl percent modified divided by 100) was retained only for auditing; neither fraction was supplied as a scalar input to the neural network.

##### Published-site maps and overlap rules

Both cell lines used GLORI for $m^6A$, $m^5C$-TAC-seq for $m^5C$, Slic-seq for inosine and BID-seq for pseudouridine. HEK293T additionally used PRAISE; HeLa used BACS for inosine and pseudouridine. Applicable RMBase 3.0 entries supplied additional known-site evidence. HeLa inosine performance comparisons used Slic-seq alone. Matches required the same chromosome, position, strand and modification within the specified cell-line scope. Duplicate coordinates were collapsed within each source. Nanopore-derived PUS7 annotations were excluded from baseline short-read unions but remained eligible for known-site retention during prediction.

DRACH status was determined from the strand-oriented genomic 5-mer. Motif-unclassified $m^6A$ candidates were retained in all-$m^6A$ totals but excluded from motif-stratified counts: HEK293T cellular RNA/IVT, 1/0; HeLa cellular RNA/IVT, 1/1. Coverage-aware recovery was the fraction of published sites satisfying all candidate thresholds among sites with D ≥10 in the original bedMethyl data.

##### Alu localization and call-burden summaries

Alu membership required central overlap with a UCSC RepeatMasker interval annotated repFamily=Alu, regardless of repeat orientation. Missing chromosome annotations were treated as unknown. Callable-A backgrounds required D ≥10, a strand-oriented reference A and an available repeat annotation. Candidate-weighted backgrounds were stratified by chromosome, strand and depth (10–19, 20–49, 50–99 and ≥100). In stratum s, the expected Alu count was n_s × A_s,Alu/A_s; counts were summed across strata and enrichment was observed/expected. Cellular and IVT RNA used their own callable backgrounds. Read-site call burden, ΣN_mod/ΣD, was summarized across all depth-eligible positions for each target.

#### Supplementary Methods S2

##### Training labels and dataset selection

Training targets were $m^6A$ and inosine. A cellular RNA candidate matching the cell-specific experimental maps or applicable RMBase 3.0 entries received a positive label. An IVT-background override changed that label to negative when the matched IVT position had at least three target calls and AF_IVT ≥0.60 × AF_native; the IVT-background override did not require IVT depth ≥10. Missing locus-level IVT coverage or absence from a published map did not create a negative label. When the entire paired IVT input was unavailable, cellular RNA labels were left unassigned. Explicit reference_cell mappings distinguished HEK293T from HEK293.

IVT candidates received negative labels. Paired IVT data at positions labeled positive in cellular RNA were retained at depth $\geq 10$ even when they fell below the ordinary target-call or AF thresholds. Records were merged by sample, coordinate and strand. A single positive target assigned the corresponding class; dual-positive sites were excluded. IVT records received false_positive. Cellular RNA records received false_positive only when both targets were explicitly negative; one-negative/one-unknown records were excluded. One merged record represents one genomic position/strand in one sample; multiple read observations supply its features.

All positives and eligible paired IVT records were retained. Additional negatives were sampled without replacement, one per positive per cell line (seed 42). The resulting 548,735 site–sample records comprised 194,592 $m^6A$, 7,036 inosine and 347,107 false_positive records. The negative class comprised 145,479 paired IVT records and 201,628 additional negatives, including 201,564 IVT and 64 IVT-comparison-negative cellular RNA records. $m^5C$ and pseudouridine were not neural-network targets. The 64 additional cellular negatives comprised 47 HEK293T and 17 HeLa records; both target labels had been explicitly overridden by the IVT comparison. These were included in the additional-negative pool, rather than selected solely because of missing reference-map support. The workflow below summarizes these branches; Table S4A–B gives constructed populations and the training/validation/test subsets.

Training-label workflow (Supplementary Methods S2). Target-specific labels are resolved into site–sample classes before negative sampling. Paired IVT observations take priority over other IVT candidates, and the one-additional-negative-per-positive rule applies only to the additional pool. The label-assignment criteria are described above.

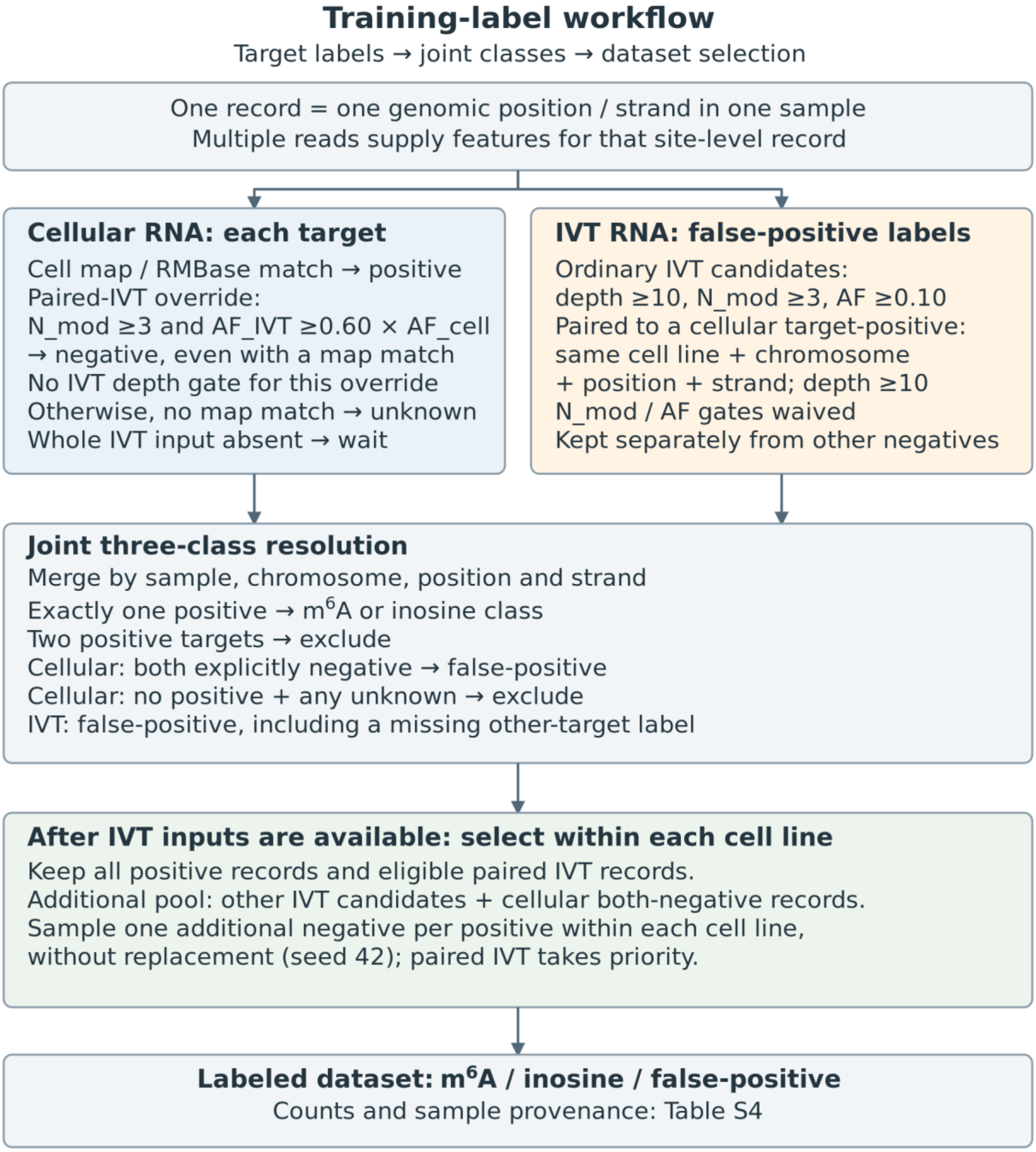


### Supplementary Methods S3

#### Read selection and feature extraction

Each site used a 19-nucleotide genomic window (±9 bases), oriented RNA 5′→3′ without stitching across exons. Eligible reads were same-strand primary alignments with minimum MAPQ zero. Unmapped, secondary, supplementary, duplicate and QC-failed records were excluded, as were reads with a deletion or reference skip at the candidate base. Uniform sampling without replacement retained at most 300 reads per site, seeded by sample, chromosome, position, strand and seed 42. All eligible reads were used when no more than 300 were available. Original coverage and AF values were calculated before sampling.

Alignment and CIGAR contexts were shared within collection tasks. Reservoirs first selected read identities; MM/ML tag decoding and feature construction were then performed only for the selected reads. Each shared context was decoded at most once per fetch, restricted to the required query positions. Contexts were released after their last use, without a whole-BAM cache. Training and prediction used the same sampling and feature definitions. Training-data preparation used four sample processes with two BAM decompression threads each; the HeLa scanner used one supervisor and four group workers with one BAM thread each. Each Parquet row stored one site’s unpadded reads, features, sequence tokens and repeat mask.

##### Feature channels

Each sampled read was represented by a $19 \times 18$ float32 matrix: eight modification scores; inverse base quality; $\log(1 + \text{insertion length})$; six MATCH/A/C/G/T/N indicators; and distances to the upstream and downstream splice junctions. Dorado BAM ML tag values were scaled as ML/255, and quality Q as $1/(Q+1)$. Missing scores and quality values were zero in model inputs and null in raw records. Matches to A/C/G/T used MATCH; mismatches or unknown reference bases used the observed A/C/G/T channel; observed N used N. Absent, deleted or skipped bases had zero base-identity channels.

Splice distances counted same-read query bases to CIGAR N junctions, including insertions and excluding deleted/skipped reference bases. Adjacent junctions had distance zero. Distances were capped at 1,000 and transformed as $\log(1+d)/\log(1001)$; a missing side used 1,000. Separate mismatch, alignment, observation and mapping-quality flags remained audit fields. Coordinates, sample identity, cellular-RNA/IVT status, published-site matches, labels, repeat families and genic annotations were not inputs to the neural network. Repeat presence entered only the sequence branch.

#### Supplementary Methods S4

##### Neural network architecture

Sequence and repeat features came from a soft-masked genome. Lowercase a/c/g/t encoded repeat presence; uppercase bases, N and padding encoded absence. Negative-strand reverse complementation also reversed the repeat mask. The sequence branch converted the 19-nucleotide window into 17 overlapping 3-mers, with 64 canonical tokens plus an unknown token and 16-dimensional token/position embeddings. Three ordered repeat flags per token passed through a bias-free Dense16 layer initialized to zero and were added to the embeddings. A two-head Transformer used layer normalization, residual connections and a 32-unit feed-forward layer. Central and mean representations were concatenated and projected to 64 dimensions.

The independent read branch applied a shared Conv1D layer with 16 filters, kernel size three, valid padding and ReLU, reducing 19 positions to 17. Learned 16-dimensional positional embeddings preceded one Transformer with two attention heads, key dimension eight per head and a 32→16 feed-forward block. Central and mean activations were concatenated and projected to 64 dimensions. Self-attention linked positions within a read; masked read attention then pooled the real reads using Dense32/tanh and a bias-free scalar score.

The two 64-dimensional vectors were concatenated and passed through Dense64, dropout 0.2, Dense32 and a three-class softmax for $m^6A$, inosine and false_positive. The model contained 23,731 trainable parameters, including 5,488 in the shared read encoder. Padding was excluded from the read encoder and assigned zero attention weight; zero-read sites were not inferred. Table S6 provides the layer dimensions and parameter breakdown; Figure S1A shows the separate encoders and read pooling, and Figure S1B shows their concatenation and classification layers.

##### Reporting annotations

Repeat-family classifications and GENCODE v44 transcript annotations were used for reporting, not training. All same-strand isoforms contributed to UTR/CDS/intron/other-exon/outside-transcript annotations. Ambiguous memberships and unknown annotations were retained explicitly. The model used only repeat presence, not Alu identity, a repeat family or a predicted RNA structure.

#### Supplementary Methods S5

##### Grouped validation, HeLa analysis and final refitting

Five-fold development pooled HEK293T and HeLa data. Identical coordinates and connected overlaps of 19-nucleotide windows were kept in one locus group across cell lines, cellular/IVT conditions, targets and strands. Each outer fold reserved approximately 20% for testing, and 10% of the remainder for validation, giving approximately 72%/8%/20% training/validation/test partitions. Groups were ordered by descending record count, with seed-42 tie breaking, and greedily assigned to the smallest test fold. For each test fold, a seeded ordering selected 10% of the remaining groups for validation. Assignment used positions and record counts without labels or features; training seeds were 42–46. Grouping was by overlapping locus rather than by gene or homologous repeat family.

Training used Adam, learning rate 0.0003, sparse categorical cross-entropy, batch size 16, a maximum of 20 epochs and early stopping with validation-loss patience three. Training-class weights were w_c = N_train/(3 × N_train,c); validation loss was unweighted. Selected epochs for folds 0–4 were 5/11/3/1/9, and completed epochs were 8/14/6/4/12. Checkpoints were selected by validation loss, and the main five-fold results summarize their reserved test sets. Fold means were equally weighted, with sample SD (ddof=1). Learning curves are shown in Figure S3A–E. Tables S4 and S8 provide fold-level test and validation results; Figure S4 and Table S9 show validation-based recognition of negative groups. Main Table 3 summarizes the model/evaluation correspondence. Supplementary Table S4A–B below displays the class/origin populations and exact fold sizes; the S Table 4 worksheet provides detailed per-class and negative-origin counts for every split.

The HeLa transcriptome-wide analysis used separate HEK293T-only weights and the highest-scoring class at each candidate site, before known-site or motif retention. HEK293T training/validation used 293,372/32,599 records; minimum HEK293T validation loss selected epoch 8. A fresh model was then refitted on all 325,971 labeled HEK293T records for eight epochs. HeLa was excluded from this weight fitting and epoch/checkpoint selection. Architecture, features and learning rate followed earlier pooled development that included HeLa, and shared genomic coordinates were retained. The analysis evaluates transfer between cell lines; it does not restrict evaluation to unseen genomic loci.

For deployment, the architecture and learning rate were fixed and the model was refitted for five epochs, the median selected epoch count, on all labeled HEK293T/HeLa records. The deployment refit used no validation split or early stopping. All reported evaluation results refer to the earlier models; no held-out score was assigned to the deployment refit.

Supplementary Table S4. Constructed labeled datasets and training subsets. Counts refer to one site in one sample; the same genomic position can occur in different sample records.

A. Constructed classes and false-positive class origins. The false-positive subtotal includes the three origin rows and is not an additional disjoint category.

| Record class / origin | HEK293T | HeLa | Pooled |
| --- | --- | --- | --- |
| $m^6A$-positive records | 119,537 | 75,055 | 194,592 |
| Inosine-positive records | 4,901 | 2,135 | 7,036 |
| False-positive: paired IVT | 77,095 | 68,384 | 145,479 |
| False-positive: additional IVT | 124,391 | 77,173 | 201,564 |
| False-positive: cellular IVT-comparison negatives | 47 | 17 | 64 |
| False-positive subtotal | 201,533 | 145,574 | 347,107 |
| All labeled site–sample records | 325,971 | 222,764 | 548,735 |

B. Evaluation and refit sizes. Selected epochs were chosen by the corresponding validation loss; completed epochs include early stopping. A dash means not used. The HEK293T-only refit uses all HEK293T labels after epoch selection, while the final pooled refit uses all labels; no reserved-test score is assigned to either refit.

| Training setting | Selected epoch | Completed epochs | Training N | Validation N | Reserved test N |
| --- | --- | --- | --- | --- | --- |
| Grouped CV fold 0 | 5 | 8 | 394,954 | 44,034 | 109,747 |
| Grouped CV fold 1 | 11 | 14 | 395,427 | 43,561 | 109,747 |
| Grouped CV fold 2 | 3 | 6 | 394,951 | 44,037 | 109,747 |
| Grouped CV fold 3 | 1 | 4 | 395,259 | 43,729 | 109,747 |
| Grouped CV fold 4 | 9 | 12 | 394,753 | 44,235 | 109,747 |
| HEK293T-only selection | 8 | 11 | 293,372 | 32,599 | — |
| HEK293T-only refit | — | 8 | 325,971 | — | — |

| Training setting | Selected epoch | Completed epochs | Training N | Validation N | Reserved test N |
| --- | --- | --- | --- | --- | --- |
| Final pooled refit | — | 5 | 548,735 | — | — |

#### Metrics and negative-label groups

For class c, precision = TP/(TP+FP), recall = TP/(TP+FN), F1 = 2TP/(2TP+FP+FN), and one-versus-rest accuracy = (TP+TN)/N. Overall accuracy is the confusion-matrix trace divided by N; macro-F1 is the mean F1 across the three classes. DRACH/non-DRACH $m^6A$ metrics include all labels within the corresponding motif stratum. Other class metrics use the full test subset. Table S10 gives the definitions.

Figure 4B–C use a separate binary, map-relative evaluation on original HeLa bedMethyl positions with D ≥10: 8,477,065 positions for all $m^6A$ and inosine, 548,259 within DRACH and 7,928,798 outside DRACH. Eight motif-unclassified depth-eligible positions are included only in the all-site universe. The all-site universe retains the original pileup scope, including non-reference-A and motif-unclassified positions. GLORI supplies 77,907 covered positives, including 63,435 DRACH and 14,472 non-DRACH sites; Slic-seq supplies 4,638. For this evaluation only, all other positions are treated as reference-negative. A positive prediction is an original target-qualified candidate before filtering, or a same-target classifier-retained candidate afterward, before known-site or DRACH retention. TP is the prediction/reference intersection; FP = predictions − TP, FN = reference positives − TP, and TN = N − TP − FP − FN. The metric formulas use the same N before and after filtering. The map-relative negative labels do not change training labels or establish chemical negatives. Figure 4C plots reference-matching fraction against covered-reference recall for all four strata, with each arrow connecting modkit (Before) to rnaModScan (After). The Fig 4 worksheet contains all four strata’s confusion counts, full-precision metrics and overlap comparisons. Supplementary Table S7 gives candidate and match counts with explicit denominators. Candidate reduction is 1 − C_after/C_before, original-match retention is TP_after/TP_before, reference-matching fraction is TP/C, and covered-reference recall is TP/P; C is the candidate count and P the fixed covered-positive count. Match retention therefore measures preservation of sites already detected, whereas recall also accounts for covered reference sites missing from the original candidate set. Precision and F1 in this analysis are defined relative to the reference-map labels.

Supplementary Table S7. HeLa candidate reduction, preservation of original reference matches and recall against DRS-covered reference sites. Before and after refer to the original Dorado/modkit candidates and same-target HEK293T-only classifier-retained candidates, before independent retention rules. References are GLORI for non-DRACH $m^6A$ and Slic-seq for inosine.

| Metric (denominator) | non-DRACH $m^6A$ | Inosine |
| --- | --- | --- |
| Original candidates (C_before) | 375,643 | 50,062 |
| Classifier-retained candidates (C_after) | 26,874 | 8,290 |
| Original reference matches (TP_before) | 5,927 | 1,427 |
| Retained reference matches (TP_after) | 5,532 | 1,425 |
| Candidate reduction, 1 − C_after/C_before (%) | 92.85 | 83.44 |
| Original-match retention, TP_after/TP_before (%) | 93.34 | 99.86 |
| Reference-matching fraction, TP/C (%), before → after | 1.58 → 20.58 | 2.85 → 17.19 |
| DRS-covered reference sites (P) | 14,472 | 4,638 |
| Recall against DRS-covered reference, TP/P (%), before → after | 40.95 → 38.23 | 30.77 → 30.72 |

Reduction = 1 − C_after/C_before; match retention = TP_after/TP_before; reference-matching fraction = TP/C; covered-reference recall = TP/P. C is the candidate count, TP is the number of candidates matching the reference, and P is the fixed number of reference sites with original DRS depth ≥10. Percentages are rounded to two decimal places.

**Map-relative accuracy increased from 95.01% to 99.15% for all $m^6A$, from 91.84% to 92.38% for DRACH $m^6A$, from 95.23% to 99.62% for non-DRACH $m^6A$, and from 99.39% to 99.88% for inosine. These values use the same depth-eligible universes before and after filtering; the large reference-negative denominator contributes to high accuracy. Full-precision values and confusion counts are provided in the Fig 4 worksheet.**

Negative-source groups were disjoint. Paired IVT at sites labeled positive in cellular RNA took priority over other high-call IVT candidates. Other IVT candidates required original depth ≥10, N_mod ≥3 and AF ≥0.10 for $m^6A$, inosine or both. Cellular RNA negatives required explicit IVT-override negatives for both targets. For negative-only groups, the percentage assigned false_positive is negative-label recall, not precision or F1 (Figure S4; Table S9).

#### Supplementary Methods S6

##### Prediction and retained-site outputs

The command rnamodscan predict --config prediction/config.yaml accepts existing bedMethyl input or runs the configured modkit pileup. rnaModScan records the tool version, command and logs. $m^5C$ and pseudouridine bypass neural-network classification. Known-site retention in cellular RNA uses the original depth ≥10, at least three target-modified reads and AF ≥0.10 thresholds. Enabled $m^5C$ and pseudouridine motif retention in cellular RNA or IVT RNA instead requires depth ≥20 and AF ≥0.40 by default (Table S11). Either applicable route can retain a candidate; motif thresholds do not restrict the known-site route.

For $m^6A$ and inosine, chromosome-sorted candidate centers were grouped across strands and targets; gaps of at least 10,000 bases started new groups. The HeLa implementation combined at most 16 consecutive groups into indexed fetches bounded by chromosome and 10 Mb, splitting oversized groups at candidate centers. Four spawned workers used independent BAM/FASTA handles and alignment buffers of at most 256 records. Strand overlap was checked before CIGAR parsing. Contexts were released between fetches, and output shards were merged in task order.

For $m^6A$ and inosine, feature preparation used the same sequence, repeat and sampled-read encoding as training. Inference restored the training masks and padding and returned three class scores for each candidate. The class with the highest softmax score was selected (argmax), without an additional minimum score or a required difference from the next-highest score. Classifier-based retention required the selected class to match the candidate’s original target modification. The upstream Dorado/modkit confidence and candidate-selection thresholds are specified in S1. Known-site and motif-based retention were applied separately; a candidate was retained if any applicable criterion was met. Table S11 defines the output flags and illustrates their combined effect. Known-site flags apply only to cellular RNA. The experimental-map flag also includes the published Nanopore PUS7 annotations described in S1.

Filtered BED files contain the original candidates retained by at least one rule, preserving their original fields, AF values and call counts. The five appended fields and motif codes are defined in Table S11. Detailed TSV decision tables retain separate binary flags for each rule, class scores, target identity, modification-call counts and annotations. No new coordinates or absent target rows are created. The HeLa classifier comparisons used candidates retained by the neural network before independent known-site or motif retention. The 8,304-site inosine set used in the coverage analysis also includes known-site retention (Supplementary Methods S9; Figure S8).

#### Motif rules and retention thresholds

Motif-based retention uses the six sequence rules below. Patterns are written as RNA in the 5′→3′ direction and matched to the strand-oriented reference sequence; brackets identify the candidate base. Candidate positions are numbered from the first nucleotide of the pattern. D = A/G/U, R = A/G, H = A/C/U and N = A/C/G/U. Unknown or boundary-padded bases do not match.

| Code | Modification and motif | RNA pattern | Candidate position |
| --- | --- | --- | --- |
| 1 | $m^6A$: DRACH [29] | DR[$m^6A$]CH | 3 |
| 2 | $m^6A$: METTL16 [47, 52] | UAC[$m^6A$]GAGAA | 4 |
| 3 | $m^5C$: NSUN6-associated [48] | [$m^5C$]UCCA | 1 |
| 4 | $m^5C$: NSUN2-associated [49] | [$m^5C$]NGGG | 1 |
| 5 | Ψ: TRUB1-associated [50] | GU[Ψ]CNANNC | 3 |
| 6 | Ψ: PUS7-associated [51] | UG[Ψ]AR | 3 |

A motif rule can retain only an existing candidate of the corresponding modification type when that rule is enabled. Both $m^6A$ rules require depth ≥10, at least three target-modified reads and AF ≥0.10. The $m^5C$ and pseudouridine rules require depth ≥20, at least three target-modified reads and AF ≥0.40 by default. These rules apply to cellular RNA and IVT RNA. Known-site retention applies only to cellular RNA and uses the original depth ≥10, modified-read-count ≥3 and AF ≥0.10 criteria, independently of motif eligibility. The expanded METTL16 pattern UAC[$m^6A$]GARAA and the broader PUS7 pattern UN[Ψ]AR are not retention rules. Sequence matching does not assess RNA structure, enzyme activity or chemical modification.

The METTL16, NSUN6, NSUN2, TRUB1 and PUS7 options are enabled in the distributed prediction and Docker configurations and are disabled when their settings are omitted. Their configuration keys are filtering.m6a_mettl16_keep, m5c_nsun6_keep, m5c_nsun2_keep, pseu_trub1_keep and pseu_pus7_keep, respectively. The filtering.auxiliary_motif_min_depth and filtering.auxiliary_motif_min_af settings default to 20 and 0.40 even when omitted; these thresholds apply only to $m^5C$ and pseudouridine motif retention. Table S12 gives the motif-matching counts, and Table S27 summarizes auxiliary final-output counts.

#### Devices and optional BAM output

Inference accepts --device cpu/auto/gpu. CPU mode hides GPUs before TensorFlow initialization; auto prefers an available GPU; gpu requires one. --cpu-threads sets intra-operation parallelism, and scores/adenine/run.json records the requested and resolved device and TensorFlow version. Optional BAM export sets the rejected target’s ML bytes to zero while preserving unrelated calls and base qualities. Optional BAM export was disabled in the reported HeLa comparisons.

### Supplementary Methods S7

#### Computing environment and execution resources

Training and HeLa analysis used x86_64 CentOS Linux 8 with two AMD EPYC 7552 CPUs (48 cores each), approximately 503.5 GiB visible RAM and two NVIDIA A100 PCIe 40-GB GPUs. The kernel was 4.18.0-240.10.1.el8_3.x86_64, glibc 2.28 and NVIDIA driver 460.32.03. POD5/BAM files and project outputs used NFSv4 storage; the genome FASTA used local XFS. These values describe the host, while task-level allocations are given below (Table S28).

rnaModScan used Python 3.10.0, TensorFlow 2.10.1, Keras 2.10.0, NumPy 1.23.5, PyArrow 19.0.1 and pysam 0.24.1. TensorFlow build metadata identified CUDA 11.2 and cuDNN major version 8. Five-fold training ran at most two workers, each with one A100; HEK293T model selection and refitting used one A100. HeLa feature extraction used one supervisor and four CPU group workers with one BAM thread each. Inference used batch size 16 and TensorFlow intra/inter-operation thread settings of four/one.

CPU and NVIDIA-GPU Docker configurations support prediction on Linux x86-64. They pin the TensorFlow 2.10.1/Keras 2.10.0 runtime used to load the distributed model and include the model and human reference catalog. Sample BAM/bedMethyl files and an assembly-matched softmasked FASTA/FAI are mounted by the user. GPU use additionally requires a compatible host NVIDIA driver and NVIDIA Container Toolkit. Build and smoke-test instructions are provided in the repository README and docker/README.md (https://github.com/uedaLabR/rnaModScan). The software is archived in Zenodo (https://doi.org/10.5281/zenodo.24546829). The reported CPU/GPU benchmarks used the host environment described above.

m6Anet 2.1.0 used Python 3.8.20 and PyTorch 1.6.0+cpu. Signal conversion used Python 3.10.22, blue-crab 0.6.0 and POD5 0.3.49; other tools were f5c 1.5, minimap2 2.28-r1209 and samtools 1.20/HTSlib 1.24. Conversion used two processes. Signal merging, minimap2 and f5c used eight threads, and applicable samtools commands used two. f5c CUDA was disabled. m6Anet dataprep and inference used eight processes, HEK293T_RNA004 and --device cpu. We used the pretrained HEK293T_RNA004 weights without retraining; GLORI supplied the reference $m^6A$ sites for the present comparison.

#### Runtime and memory measurements

From existing Dorado/modkit outputs, the measured HeLa workflow with GPU inference took 161.85 min: candidate processing, 23.42 min; features/indexing, 83.89 min; annotation, 1.75 min; preparation, 6.93 min; inference, 22.73 min; and filtering, 23.14 min. Basecalling and pileup were excluded. CPU inference on the same 507,501 prepared sites took 26.28 min, using the same model, batch size and thread settings with GPUs hidden. Estimated full-CPU workflow time was 165.40 min; only the CPU inference stage was directly remeasured.

Inference timing included process startup, model loading, input restoration, prediction, writing and exit. CPU maximum RSS from GNU time was 676,828 KiB (0.6455 GiB). GPU-worker RAM, measured from 30-second-sampled VmHWM, was 3,085,000 KiB (2.9421 GiB), with per-process VRAM of 1,551 MiB (1.5146 GiB). The GPU-workflow process-group RSS sum peaked at 6.50 GiB. Monitoring began approximately 44 s after startup and sampled every 30 s. Table S29 distinguishes these measurement scopes; full-CPU workflow peak RAM was not measured.

#### Supplementary Methods S8

##### HeLa comparisons, m6Anet processing and motif analysis

HeLa candidate sets were defined by the fixed HEK293T-trained model’s highest-scoring class matching the original Dorado target. Matches to published maps required identical GRCh38 chromosome, zero-based position and strand, with no liftover or contig renaming. Full published catalogues and DRS-covered subsets were analyzed separately. The comparisons in this section use classifier-only predictions.

blue-crab conversion excluded four of 1,473 POD5 files because of signal-decompression errors: 16,000 of 5,888,735 input reads (0.27%). The remaining 1,469 files were processed with m6Anet 2.1.0, HEK293T_RNA004, CPU inference and 1,000 sampling iterations. Transcript coordinates used GENCODE v44 exons; the genomic candidate was the center of the event-aligned 5-mer (eventalign position +2), traversing negative-strand exons in RNA order. All 184,624 transcript-site 5-mers were checked against the transcript FASTA. Duplicate genomic position/strand records were collapsed by maximum isoform probability, yielding 175,079 loci.

Primary comparisons used genomic DRACH status. Among 225 transcript-DRACH/genomic-non-DRACH splice-context sites, one met the site-probability cutoff of 0.8 and none met 0.9; the splice-context sites were kept outside the genomic-DRACH set. The primary m6Anet site-probability threshold of 0.8 was selected after inspection of the 0.9 counts; the originally recommended 0.9 [25] and a more permissive 0.7 were also reported. m6Anet event alignment required at least 20 reads and MAPQ 20, compared with depth 10 and MAPQ zero for rnaModScan. Threshold comparisons used the full GLORI and rnaModScan DRACH sets (129,124 and 79,699 sites) at all m6Anet cutoffs, without restricting them to positions scored by m6Anet (Figures S5 and S6A–B; Table S15).

Covered non-DRACH GLORI comparisons used sites with depth $D \geq 10$ in the original bedMethyl data (Figure S6C). Slic-seq recovery used the same coverage criterion and separated sites missed before filtering from sites removed by rnaModScan. Figure 1G uses the broader HeLa Slic-seq/BACS reference union, whereas the HeLa filtering evaluation uses Slic-seq alone.

##### Sequence and repeat summaries

Non-DRACH sequence analysis used 11-nucleotide windows (±5 bases), oriented RNA 5′→3′. The GLORI and rnaModScan sets and their shared/exclusive subsets covered 56,979 unique complete windows. DNA and RNA FASTA files were generated using A/C/G/T and A/C/G/U, respectively, for WebLogo input. Sequence logos for the complete GLORI and rnaModScan groups used WebLogo 3.9.0 [53], an equiprobable RNA background and information-content units (bits), without a prior or small-sample correction (Figure S9C–D). Minimum DRACH distance counted the central 5-mer positions inconsistent with D={A,G,U}, R={A,G}, A, C and

H={A,C,U}; ambiguous bases were missing, not substitutions. Non-DRACH distances ranged from one to four (Figure S10). One-substitution fractions are reported in the main text; Tables S17–S18 provide the complete distance distributions. Position-wise Jensen–Shannon divergence used base-2 logs and was averaged over the 11 positions. Sequence and repeat presence are model inputs, so these descriptive distributional comparisons provide supporting biological consistency rather than independent site-chemistry validation.

A descriptive sequence screen counted candidate-aligned UAC[$m^6A$]GAGAA and UAC[$m^6A$]GARAA (R=A/G) nonamers in strand-oriented non-DRACH contexts, with the candidate adenosine at position 4 [47, 52]. Counts used original Dorado candidates, GLORI, classifier-retained sites and shared/exclusive subsets before known-site retention (Table S19). The expanded motif includes the canonical motif; their counts are not additive. RNA structure and METTL16 dependence were not assessed.

Repeat families were assigned from UCSC hg38 RepeatMasker intervals at the central base, regardless of orientation. Each unique site was counted once in exclusive composition; multi-family overlaps were labeled Multiple_families. Any-Alu summaries included all Alu overlaps, including multi-family sites. Missing chromosome annotation was Unknown_contig, distinct from non-repeat. Figure 5B used exclusive Alu/other-repeat/non-repeat categories, giving Alu precedence. Full and DRS-covered Slic-seq distributions were kept separate (Figure S11A and S11B, respectively).

#### Supplementary Methods S9

##### Transcript-region and region-specific Alu annotations

Reporting-only annotation covered 75,007 HeLa position/strand sites using GENCODE v44 GRCh38 GFF3. Coordinates were converted from one-based closed intervals to zero-based half-open intervals. All 252,835 same-strand transcripts and their isoforms were considered. Sites with conflicting transcript-region assignments were labeled Ambiguous_regions; transcript IDs and individual memberships were retained.

CDS and stop codons were coding. Explicit 5′/3′ UTR annotations were used when available; otherwise terminal coding-exon segments were assigned relative to CDS boundaries in RNA orientation. Noncoding exons, introns, other exons, outside-transcript sites and unknown annotations were distinct categories. No CDS/UTR/intron priority or representative-isoform selection was imposed.

Each unique site contributed once to exclusive source-level fractions. Inclusive isoform flags were summarized separately. Within each region, the any-Alu fraction was the number of Alu-overlapping sites divided by all sites in that region; empty denominators were undefined. Figure S12A pools other-exon, outside-transcript and unknown categories as Other, whereas Table S21 separates them. Figure S13 and Table S22 give within-region Alu counts. Slic-seq uses poly(A) selection followed by fragmentation [7]; editing associated with inverted 3′-UTR Alu elements is described in [54].

For the CDS database comparison (Figure S12B), a site was counted as CDS only when every overlapping same-strand GENCODE v44 isoform annotated it as CDS; positions classified as UTR, intron or any other region in another isoform were excluded. Unique GRCh38 position/strand sites were matched exactly to the RMBase 3.0 inosine catalogue [41], which pools human biosamples rather than providing a HeLa-specific reference. We compared original threshold-qualified modkit candidates, classifier-retained rnaModScan candidates before independent reference retention, and the full HeLa Slic-seq catalogue. The existing DRS-depth criterion (at least 10 reads) defined covered Slic-seq sites. Database absence alone was not treated as proof of a false call.

#### Metagene analysis

Metagene profiles (Figure 5C–D) compared original and classifier-retained $m^6A$ candidates, including DRACH and the single motif-unclassified candidate, and inosine candidates with the full GLORI and Slic-seq catalogues. We used same-strand GENCODE v44 protein-coding transcripts with nonempty spliced 5′ UTR, CDS and 3′ UTR segments, merging overlaps within segments; introns and noncoding transcripts were excluded. Sites were oriented RNA 5′→3′, and each unique genomic site contributed unit weight shared equally across compatible complete coding transcripts. Each segment was rescaled to 30 bins (90 per profile), with total profile mass normalized to 100% of plotted sites. No read-depth, transcript-abundance or adenine-opportunity correction was applied. The Fig 5 worksheet reports full and plotted group sizes, exclusions, weighted bin counts, normalized fractions and descriptive Jensen–Shannon divergence (base-2 logs) and total-variation distances from the corresponding reference. These profiles describe coding-exonic subsets, separately from the all-isoform categorical summaries in Figures S12A and S13.

For the metagene scatter comparisons (Figure S14A–D), corresponding bins from Figure 5C–D were paired in RNA 5′→3′ order: 30 bins each for 5′ UTR, CDS and 3′ UTR. Each profile was normalized to 100% of its plotted coding-exonic sites. Pearson’s r was calculated over all 90 paired bin fractions for each original or classifier-retained profile against GLORI (all $m^6A$, including DRACH; Figure S14A–B) or Slic-seq (inosine; Figure S14C–D). Scatter plots use identical axes within each modification and show the identity line. Correlations describe profile shape, rather than site-level agreement; normalized neighboring bins are dependent, so no inferential P values were assigned. Jensen–Shannon divergence (base-2 logs) complements correlation by measuring differences between the normalized profiles. The S Fig 14 worksheet contains all paired fractions, Pearson and Spearman correlations, profile distances, denominators and exclusions.

#### Reciprocal Slic-seq and DRS coverage comparisons

A separate descriptive coverage analysis used the final reported inosine sites after classifier and independent known-site retention. The 8,304 final sites comprised 8,290 classifier-retained sites plus 14 known-site-retained sites, including two additional Slic-seq matches. These final reported sites were analyzed separately from the classifier-only benchmarks. Exact GRCh38 coordinate-and-strand matching defined reciprocal groups. On the Slic-seq side, the full 26,372-

site catalogue [7] contained 1,427 sites overlapping the final set and 24,945 nonoverlapping sites. Each Slic-seq site contributed the arithmetic mean of its available coverage values from two published HeLa replicates; single-replicate sites retained that value, and missing replicate entries were not zero. On the DRS side, all 8,304 final sites had recorded read depths from the single HeLa DRS dataset: 1,427 matched Slic-seq and 6,877 did not. DRS values were not averaged across replicates. This reciprocal DRS population was not restricted to the covered Slic-seq-reference subset used in the classifier-only recall analysis. Each site contributed once within its assay population, with strands pooled only for display. Gaussian-kernel densities were estimated on log10 coverage with one common pooled Scott bandwidth within each assay and unit-area normalization within each group. Kernel smoothing did not assume Gaussian-distributed coverage. Medians, interquartile ranges and raw-scale sample variance with denominator $n-1$ were also reported (Figure S8). Assay-specific coverage levels and population denominators are not directly comparable. Slic-seq enrichment coverage is not an estimate of RNA abundance or editing fraction. Because final reporting includes reference-based retention, these overlaps are descriptive rather than independent validation; no causal benefit of increasing DRS reads was tested.

#### Supplementary Methods S10

##### Neighboring read-feature summaries

For each original HeLa target, candidates were grouped according to whether the classifier retained or rejected them. At each site, features were averaged over the sampled reads and offsets −9…−1/+1…+9; sites then received equal weight. Modification scores used ML/255, retaining input zeros. Canonical reference neighbors were A for $m^6A$/inosine/Am, C for $m^5C$/Cm, G for Gm and T(U) for pseudouridine/Um. Missing quality values were excluded. The mismatch fraction was mismatching A/C/G/T divided by all matching-or-mismatching A/C/G/T observations, excluding N and absent bases. Undefined summaries were omitted.

Figure S15A–D shows neighboring base quality, mismatch fraction, $m^6A$ scores and inosine scores, respectively, as medians, interquartile ranges and 5th–95th percentiles. Figure S16A–C gives offset-specific target-score averages for DRACH $m^6A$, non-DRACH $m^6A$ and inosine, respectively. Figure S17A–B shows retained- and rejected-group medians for all eight score channels, and Figure S17C shows their log2 ratios (Table S25).

#### Supplementary Methods S11

##### Input replacement with the fixed fold 0 model

The validation-loss-selected fold 0 checkpoint was evaluated on its complete test set of 109,747 site–sample records: 38,944 $m^6A$, 1,439 inosine and 69,364 false_positive. Model weights, candidate-selection thresholds and the sampled-read sets were fixed. The fold 0 checkpoint was a separate model from the HEK293T-trained model used for the HeLa comparisons.

Sequence donors were matched by sampled-read-count bins (1–29, 30–99, 100–299 and 300). All 17 overlapping 3-mer tokens were transferred together as one window. Repeat masks were transferred as complete 19-position masks; the combined sequence/repeat control used the same donor. Read-branch base identities were unchanged.

The eight modification scores were transferred together from donor pools matched by observed canonical base, offset and read-count bin. Uniform-priority pools held at most 4,096 score vectors per stratum (seed 42). The primary replacement changed neighboring offsets with the center fixed; controls changed the center only or all 19 positions. N, absent and padded positions remained unchanged. Quality donors matched observed base, offset and read-count bin, including N, and replaced only positive observed inverse-quality values. Missingness, padding and read counts were preserved.

Baseline plus seven replacement conditions with seeds 17, 43 and 101 yielded 22 score sets. F1 loss was unchanged-input F1 minus replaced-input F1, in percentage points, before additional retention rules. Baseline macro-F1 was 95.25%; DRACH $m^6A$, non-DRACH $m^6A$ and inosine F1 were 98.68%, 77.94% and 92.26%. Reported means and sample SDs summarize the three replacement draws.

Unchanged-input baseline predictions were generated in the same process as the replacement analyses to control numerical variation. Repeated unchanged-input checks showed no probability or class differences. Figures S18A–D and S19A–D and Table S26 use this baseline. These experiments measure the sensitivity of the fixed model to the specified input replacements; the model was not retrained after removing an input.

#### Supplementary Methods S12

##### Neighboring inosine-score comparisons

The endpoint was each site’s mean Dorado inosine score (ML/255) over sampled reads and neighboring strand-oriented reference-A positions at offsets $-9 \ldots -1/+1 \ldots +9$. The center was excluded and sites had equal weight. Input zeros were retained; sites without an eligible reference-A summary were excluded.

Of 50,062 original HeLa inosine candidates, the classifier retained 8,290 and rejected 41,772. Excluding 121 and 1,176 undefined endpoints left 8,169 and 40,596 sites. Independently, Slic-seq matching divided the original candidates into 1,427 matches and 48,635 nonmatches; excluding one and 1,296 undefined endpoints left 1,426 and 47,339. Two of the original Slic-seq matches were removed by filtering, leaving 1,425 retained matches.

Group comparisons used two-sided asymptotic Mann–Whitney U tests with tie and continuity corrections. Cliff’s $\delta$ was $2U/(n1 \times n0)-1$, with retained or Slic-seq-matching sites as the first group; superiority probability was $(\delta+1)/2$. Underflowing P values were recorded as $P<10^{-300}$ with log10 P retained.

Genomic-block sensitivity analyses fitted an OLS intercept and group indicator for the unadjusted mean difference. Clusters were chromosome/strand/floor(position/block width), using 1-kb and 10-kb blocks. All valid sites entered the CR1 covariance calculation with correction $G/(G-1) \times (N-1)/(N-2)$, where G was the number of blocks and N the number of sites. Wald 95% confidence intervals and two-sided P values used the asymptotic normal distribution. Descriptive strata were Alu/non-Alu and read-count bins 10–29, 30–99, 100–299 and 300 (Table S23). These post hoc tests were exploratory and were not used to select the model or retained candidates.

#### Consolidated interpretation note

Published-site and IVT-derived labels support classification assessment but do not establish the chemical state of every site or molecule. Short-read maps are incomplete, coverage differs across methods, and sampled validation precision need not equal transcriptome-wide precision. The held-out grouped tests and HEK293T-trained HeLa analysis have the evaluation scopes stated in S5. Repeat-composition shifts and feature associations describe model behavior; input replacements are not additive feature contributions or retraining ablations. BAM editing applies site-level decisions rather than recalibrating per-read probabilities. Runtime and memory comparisons retain the measurement scopes in S7; the full-CPU workflow time is an estimate.

#### Supplementary expanded results

##### Background-adjusted Alu localization

The callable-A background for HEK293T cellular RNA contained 9,568,943 positions, 83,527 inosine candidates and 11,109 Alu-associated candidates (13.30%). Candidate-weighted chromosome/strand/depth matching gave observed/expected Alu ratios of 3.52 and 3.64 in HEK293T and HeLa cellular RNA, compared with 0.62 and 0.64 in their IVT controls (Table S14). Among Slic-seq sites in the eligible HEK293T adenine background, 11,933 of 12,594 overlapped Alu (94.75%; Figure S2B).

##### Validation composition and negative-source recognition

Per fold, training contained 394,753–395,427 records, validation 43,561–44,235 and testing 109,747. The 347,107 negative labels comprised paired IVT at $m^6A$/inosine sites labeled positive in cellular RNA (142,078/3,401), other high-call IVT $m^6A$/inosine/both sites (182,183/18,821/560) and 64 cellular RNA dual negatives. Negative-label recognition was 99.04 ± 0.35% and 96.51 ± 2.88% for the paired IVT groups, and 97.14 ± 1.11%, 92.74 ± 4.02% and 91.97 ± 4.56% for the other high-call IVT groups. All 6–8 cellular RNA dual negatives per validation fold were recognized (Figure S4; Tables S4 and S8–S9).

##### m6Anet scope and non-DRACH sequences

At m6Anet thresholds of 0.7, 0.8 and 0.9, the genomic DRACH sets contained 16,189, 11,580 and 6,896 sites, respectively (Figures S5, S6B and S6A). In each comparison, the full GLORI and classifier-retained rnaModScan DRACH sets remained fixed at 129,124 and 79,699 sites (Table S15).

Non-DRACH sets comprised 35,637 GLORI and 26,874 rnaModScan sites, with 5,532 shared sites, 30,105 GLORI-only sites and 21,342 rnaModScan-only sites. One-substitution DRACH proximity was 66.31% for GLORI and 78.04% for rnaModScan; the GLORI-only/rnaModScan-only/shared fractions were 60.41%/72.76%/98.39% (Figure S10). rnaModScan-only 5-mers favored CAACA, CCACA and CTACA, whereas GGACG was frequent among shared sites. Mean 11-position Jensen–Shannon divergence was 0.05096 bits. Full distance distributions, including the two-substitution categories, are provided in Tables S17–S18.

#### Transcript regions and Alu localization

Full Slic-seq counts were 15,489 intronic sites (58.73%), 4,929 3′-UTR sites (18.69%) and 5,513 isoform-ambiguous sites (20.90%). In the DRS-covered Slic-seq subset, the corresponding counts were 268 (5.78%), 2,217 (47.80%) and 2,081 (44.87%; Figure S12A). rnaModScan predictions were 0.31% 5′ UTR, 2.00% CDS, 8.15% intron, 41.06% 3′ UTR and 37.04% ambiguous; 172 sites (2.07%) lacked GENCODE annotations. Inclusive any-3′-UTR membership was 34.04% in full Slic-seq, 88.46% in covered Slic-seq and 70.81% in rnaModScan.

Within unambiguous 3′ UTRs, Alu overlap was 4,681/4,929 (94.97%) in Slic-seq and 1,910/3,404 (56.11%) in rnaModScan; the corresponding intronic fractions were 92.17% and 67.60%. Thus, region composition alone does not account for the aggregate Alu difference (Figures S12A and S13; Tables S21–S22).

CDS sites meeting the same all-isoform annotation criterion comprised 3,344 original modkit candidates, 166 classifier-retained rnaModScan candidates and 20 Slic-seq sites; their RMBase-matching counts were 0, 0 and 9, respectively (Figure S12B). Six of the 20 Slic-seq CDS sites had at least 10 DRS reads, but none was present among the original modkit candidates or classifier-retained sites.

Across the 90 coding-exonic metagene bins, filtering increased Pearson’s r with GLORI from 0.680 to 0.905 for all $m^6A$ (Figure S14A–B) and with Slic-seq from 0.804 to 0.912 for inosine (Figure S14C–D). Jensen–Shannon divergence also decreased, from 0.05725 to 0.04053 bits for $m^6A$ and from 0.17201 to 0.04760 bits for inosine, supporting closer normalized profiles after filtering. These comparisons use the same plotted subsets as Figure 5C–D; they do not measure agreement at individual modification sites.

#### Upstream inosine recovery

In HEK293T, 4,066 of 12,594 DRS-covered Slic-seq sites met the original candidate thresholds (32.29%), leaving 8,528 sites absent before filtering. In HeLa, rnaModScan retained 1,425 of the 1,427 original Slic-seq matches while removing 41,772 of 50,062 candidates. The removed set contained 41,770 candidates without a Slic-seq match and two with a match. Filtering cannot recover sites absent from the original candidate set.

#### Neighboring base qualities, mismatches and modification scores

Median neighboring Phred quality was 28.81 for retained and 27.49 for rejected inosine candidates, with mismatch fractions of 0.444% and 0.501% (Figure S15A–B). For non-DRACH $m^6A$, the corresponding qualities were 28.39 and 28.77 and mismatch fractions were 0.467% and 0.351%. Neighboring $m^5C$ scores, displayed on the 0–100 scale, had retained/rejected medians of 11.02/8.06 for non-DRACH $m^6A$ and 9.46/7.03 for inosine (Figure S17A–B). Other score channels varied by target and context, without a uniform excess in rejected candidates (Figures S15C–D, S16A–C and S17C; Tables S24–S25). For neighboring inosine scores in inosine candidates, the mean retained–rejected difference was 0.0390 (95% CI, 0.0351–0.0428; $P=2.66×10^{-87}$), with standard errors clustered by 10-kb genomic blocks. A separate comparison using Slic-seq support showed the same direction: matching candidates had higher neighboring scores than nonmatching candidates (medians 0.0859 and 0.0376; Supplementary Table S23). This agreement links the local-score pattern to both classifier retention and reference-map support.

##### CPU execution

CPU inference processed all 507,501 prepared sites in 26.28 min, compared with 22.73 min using the GPU. The longest measured stage was feature extraction and indexing, at 83.89 min. Tables S28–S29 provide the complete environment, runtime and memory records.

#### Supplementary statement on AI assistance

OpenAI Codex and ChatGPT assisted document translation, language editing, consistency checks and reference verification. The authors designed and implemented the main rnaModScan program, with AI assistance for selected subroutines, test code and supporting checking scripts.

### Supplementary Figure S1

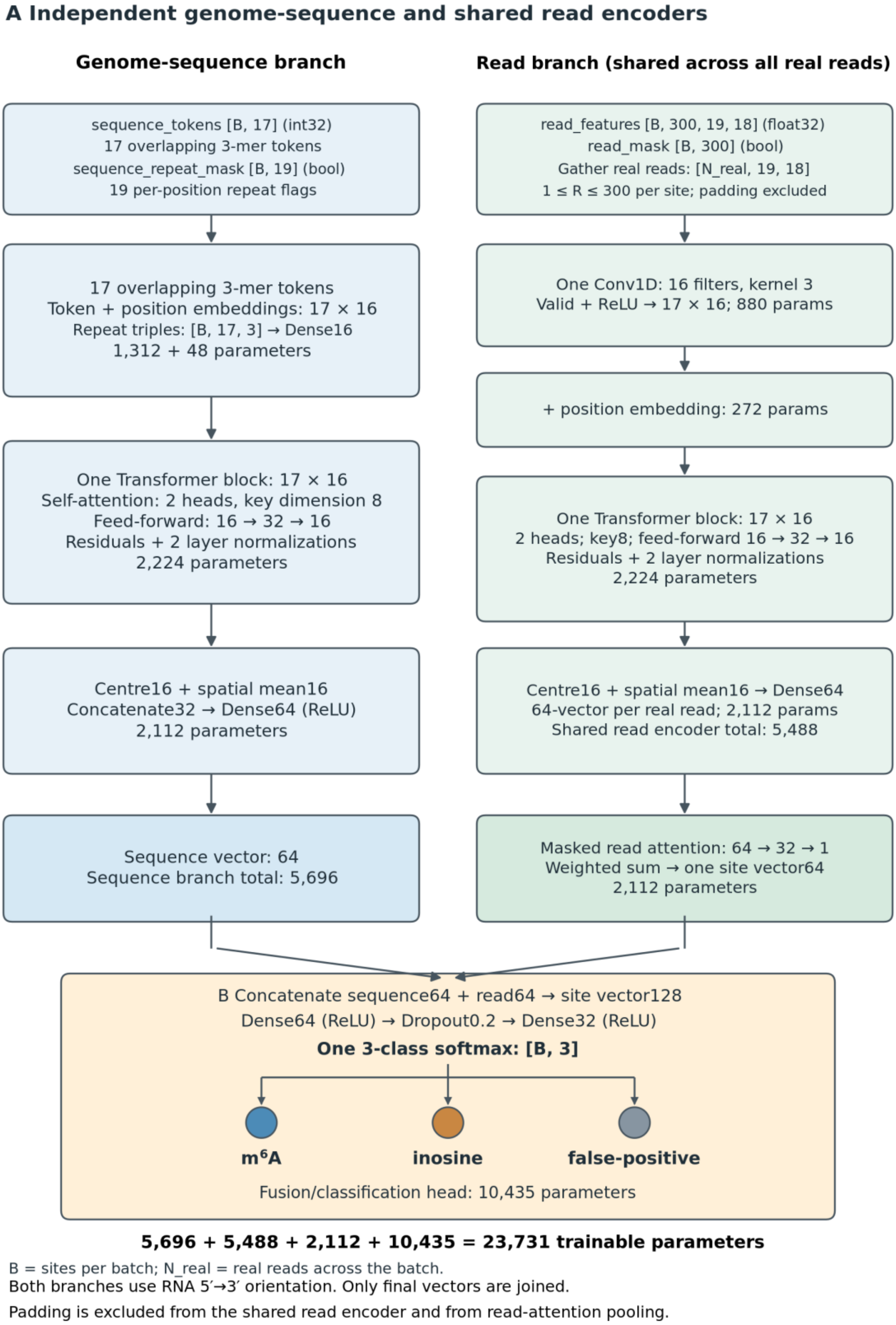

Supplementary Figure S1. Three-class neural network architecture. (A) Independent sequence and shared read encoders, including masked read-attention pooling. Input dimensions are shown for batches of B sites; N_real denotes the total number of observed reads in the batch. The sequence branch encodes 17 overlapping 3-mers and repeat flags from a 19-nucleotide window; the 19-position repeat mask is converted internally to 17 ordered triples. The read branch uses one shared Conv1D and one Transformer per real read, with input shape [N_real, 19, 18]. Central and mean representations yield 64-dimensional vectors, and masked attention pools reads into one site vector. Padding is excluded from the shared encoder and attention sum. (B) Sequence and read vectors are concatenated before dense layers and one three-class softmax output [B, 3]. The three nodes denote $m^6A$, inosine and false-positive probabilities, which sum to 1 per site (false_positive in the software). The total is 23,731 trainable parameters (Table S6).

### Supplementary Figure S2

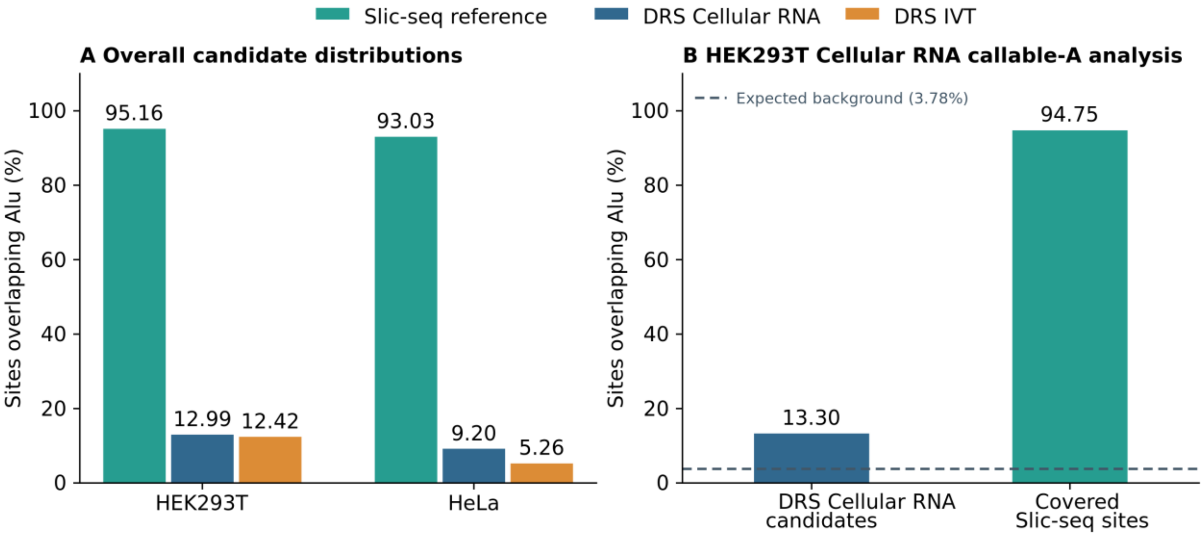


Supplementary Figure S2. Inosine Alu localization in cellular RNA, IVT and Slic-seq. (A) Overall Alu fractions, using each candidate or Slic-seq set as denominator. (B) Comparison of HEK293T cellular RNA at reference-A positions covered by at least 10 DRS reads. The dashed line shows the expected Alu fraction among covered A positions, weighted to match the candidates’ chromosome, strand and read-depth distribution (3.78%). Observed fractions are 13.30% among candidates (3.52-fold enrichment) and 94.75% among covered Slic-seq sites. Panel B excludes 2,771 candidates without a strand-oriented reference A, so its candidate denominator differs from panel A. Table S14 gives all four sample backgrounds.

### Supplementary Figure S3

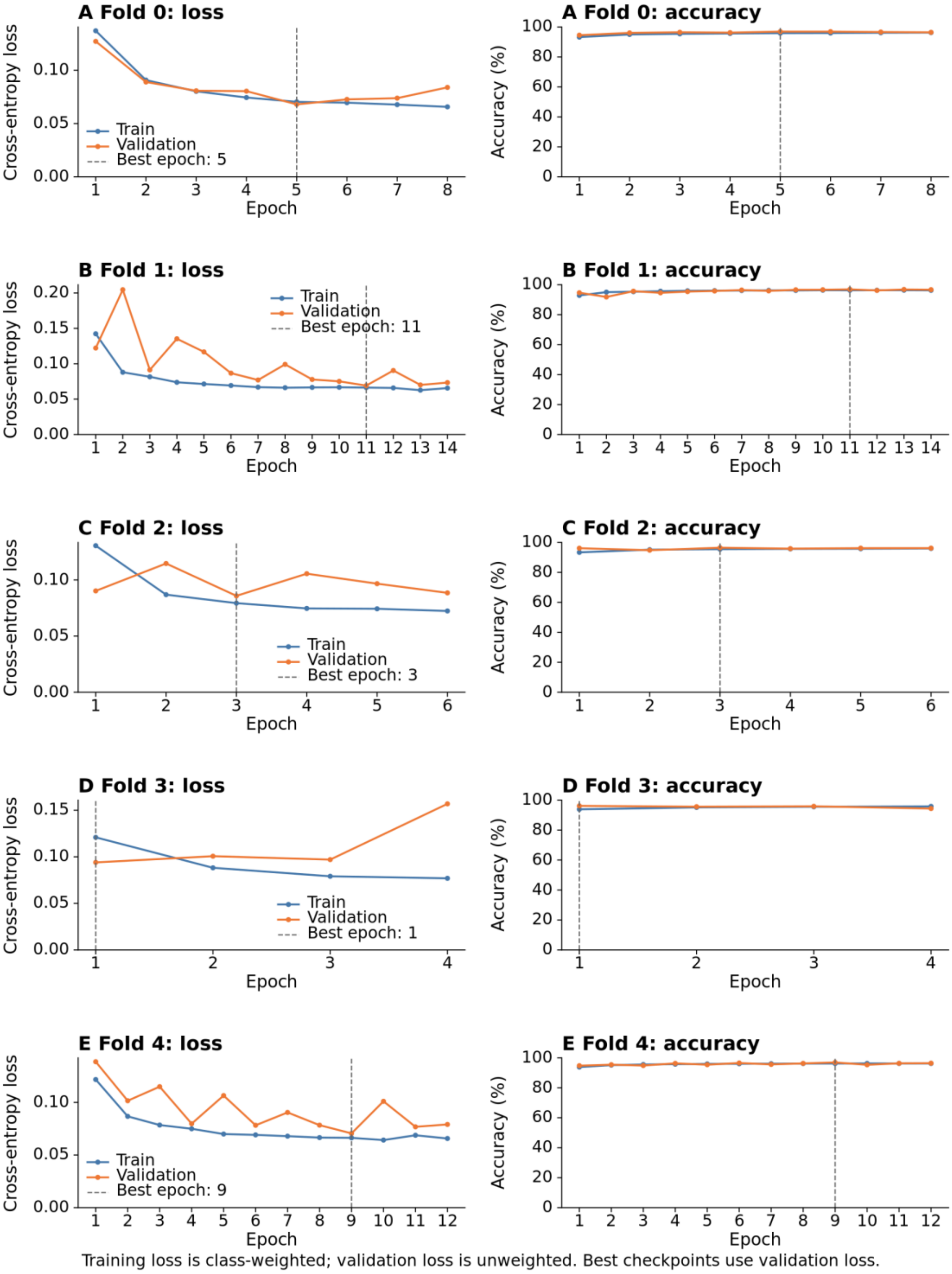


Supplementary Figure S3. Training and validation curves at learning rate 0.0003. Rows A–E show folds 0–4, with loss on the left and overall accuracy on the right. All 44 completed epochs are shown. Dashed lines mark the lowest-validation-loss epochs: 5, 11, 3, 1 and 9. Training loss uses class weights; validation loss is unweighted. Table S4 and the figure-data workbook provide the numerical records.

### Supplementary Figure S4

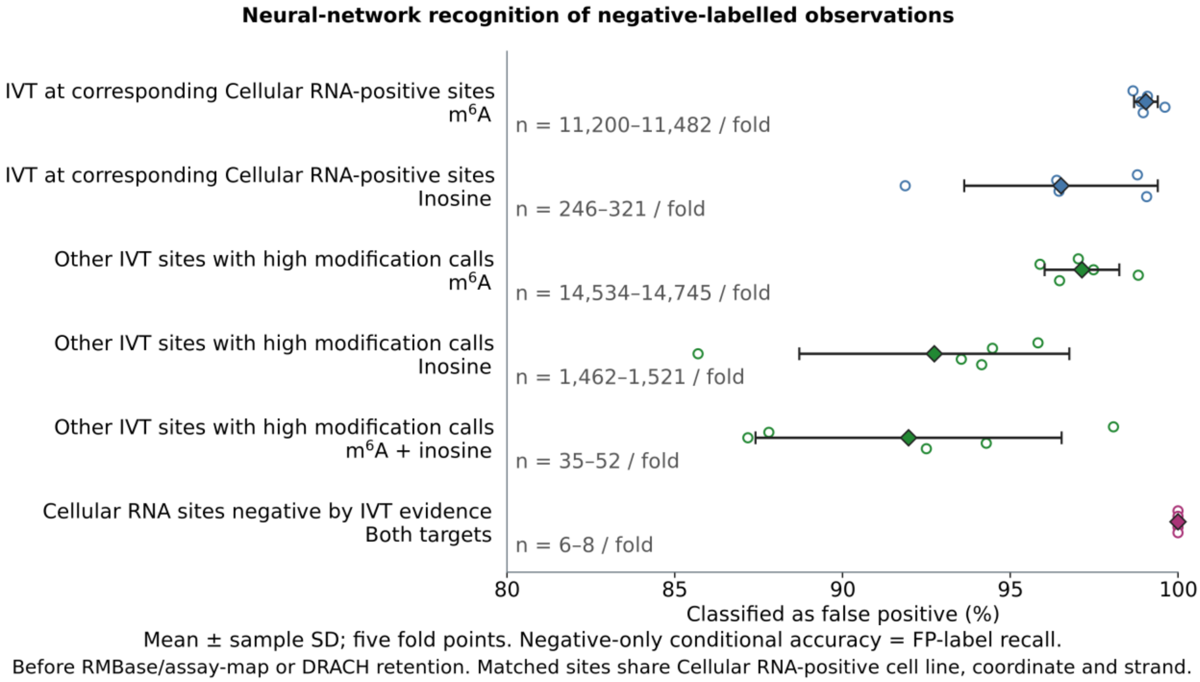



Supplementary Figure S4. Recognition of negative-label groups by source. Filled diamonds and intervals show mean ± sample SD across five validation folds; open circles show individual folds. Paired IVT groups match sites labeled positive in cellular RNA by cell line, position and strand. Other high-call IVT groups require depth ≥10, N_mod ≥3 and AF ≥0.10. Cellular RNA negatives require both targets to be negative under the IVT override. The plotted value is the fraction assigned false_positive; sample ranges are records per validation fold (Table S9).

### Supplementary Figure S5

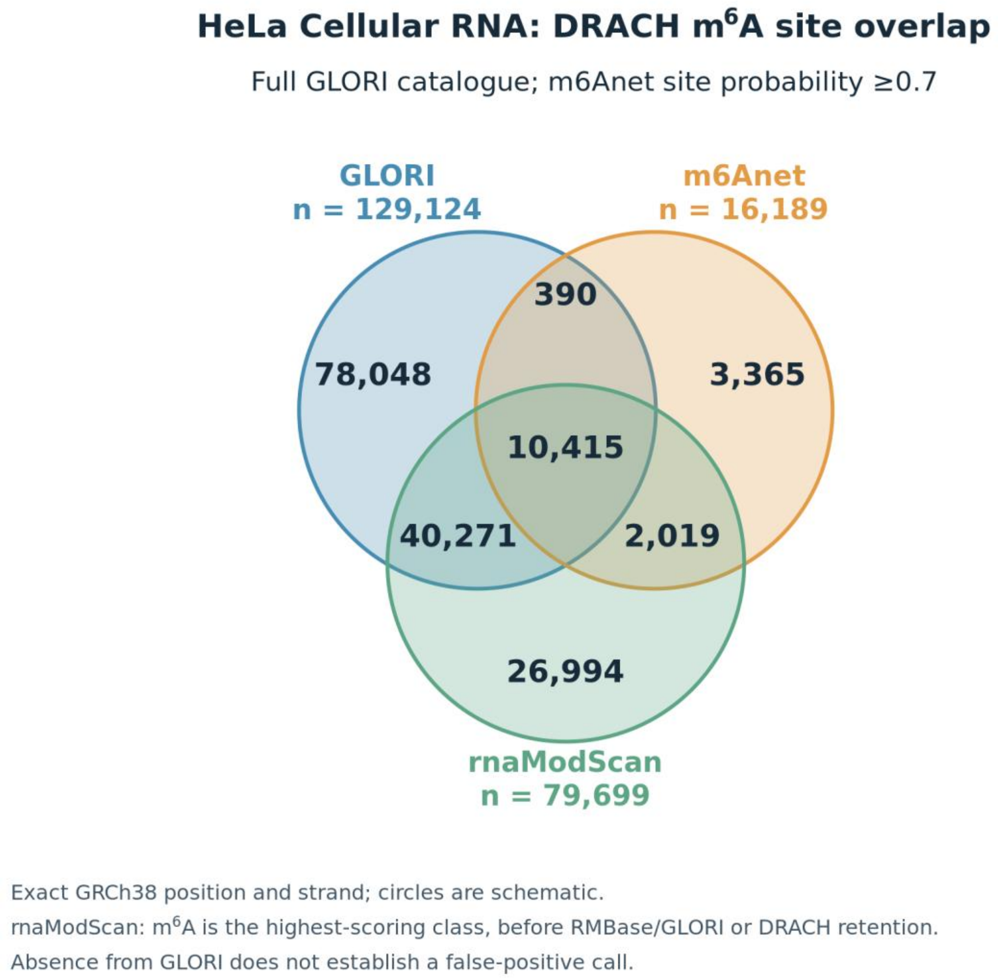



Supplementary Figure S5. HeLa DRACH $m^6A$ comparison at m6Anet site probability ≥0.7. GLORI and rnaModScan sets are the same as in Figure 4A. Matches require identical GRCh38 positions and strands. Venn regions show exact counts; rnaModScan predictions precede known-site and DRACH retention.

### Supplementary Figure S6

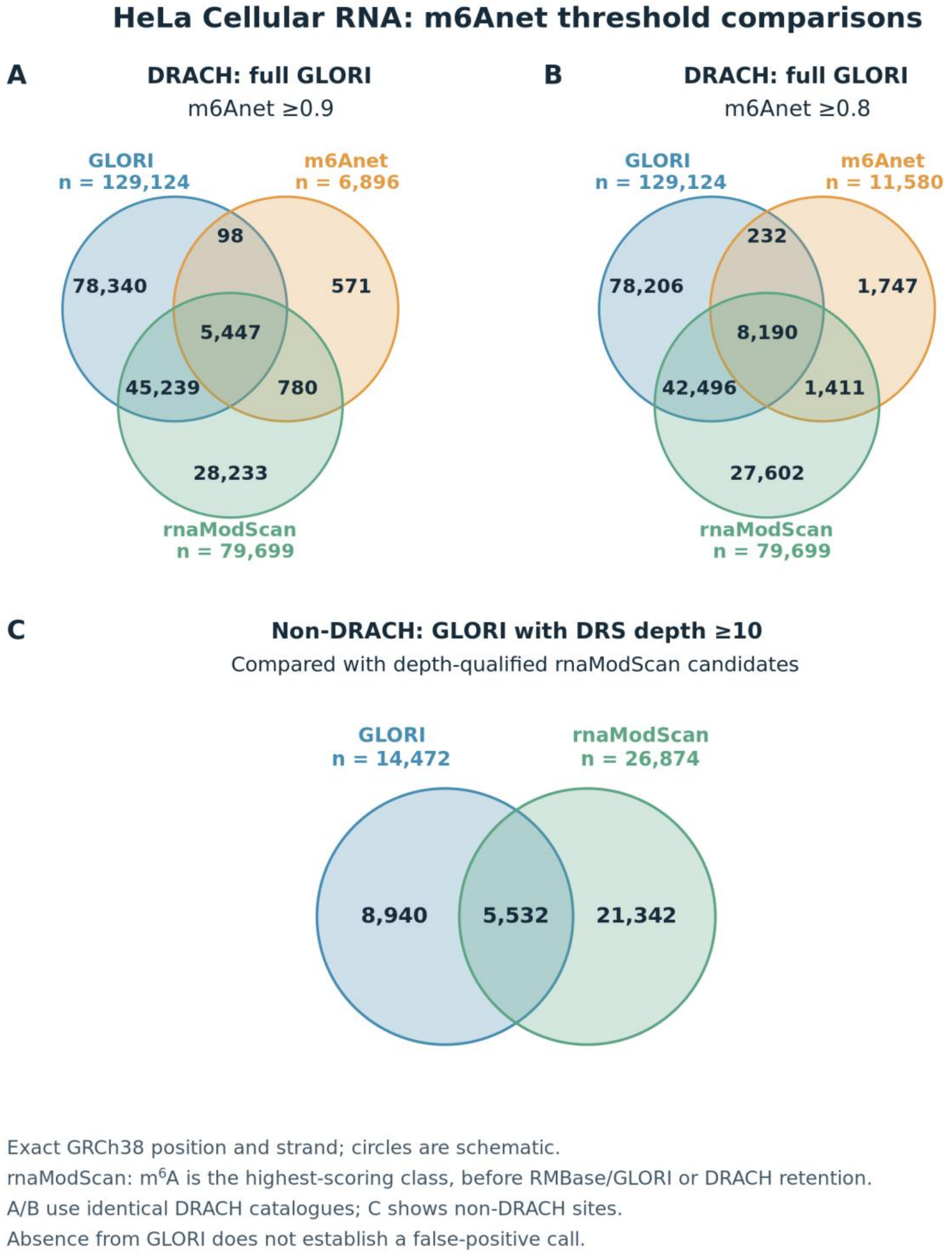


Supplementary Figure S6. HeLa $m^6A$ comparisons at different m6Anet thresholds. (A–B) Both panels use the same full DRACH catalogues: 129,124 GLORI sites and 79,699 classifier-retained rnaModScan sites. Only the m6Anet site-probability cutoff changes, from ≥0.9 in A (6,896 sites) to ≥0.8 in B (11,580 sites); 0.9 was recommended in the original study [25]. No restriction to m6Anet-scored positions is applied to the GLORI or rnaModScan sets. (C) A separate non-DRACH comparison of GLORI sites with original DRS depth ≥10 and depth-qualified rnaModScan candidates. Matches require identical GRCh38 positions and strands. Table S15 also supplies the ≥0.7 comparison with the same full DRACH catalogues.

### Supplementary Figure S7

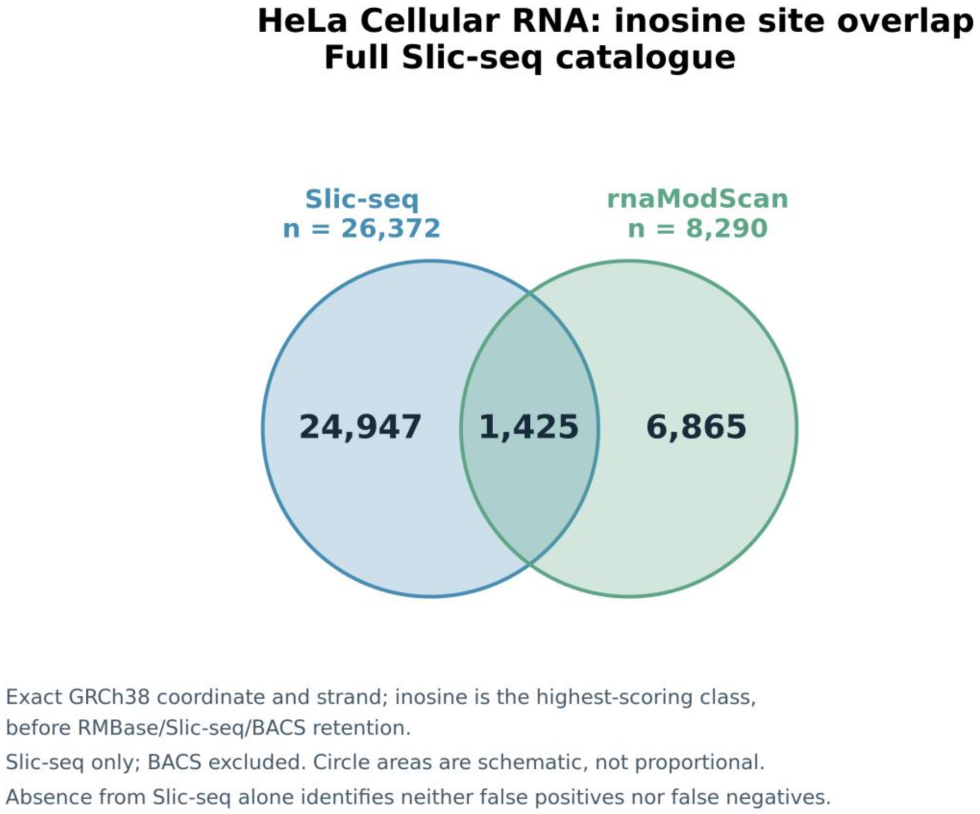


Supplementary Figure S7. HeLa inosine overlap between Slic-seq and the HEK293T-trained classifier. Exact GRCh38 position/strand matching gives 1,425 shared sites among 26,372 Slic-seq sites and 8,290 rnaModScan predictions. Predictions precede known-site retention. Table S16 separately reports recovery of DRS-covered Slic-seq sites.

### Supplementary Figure S8

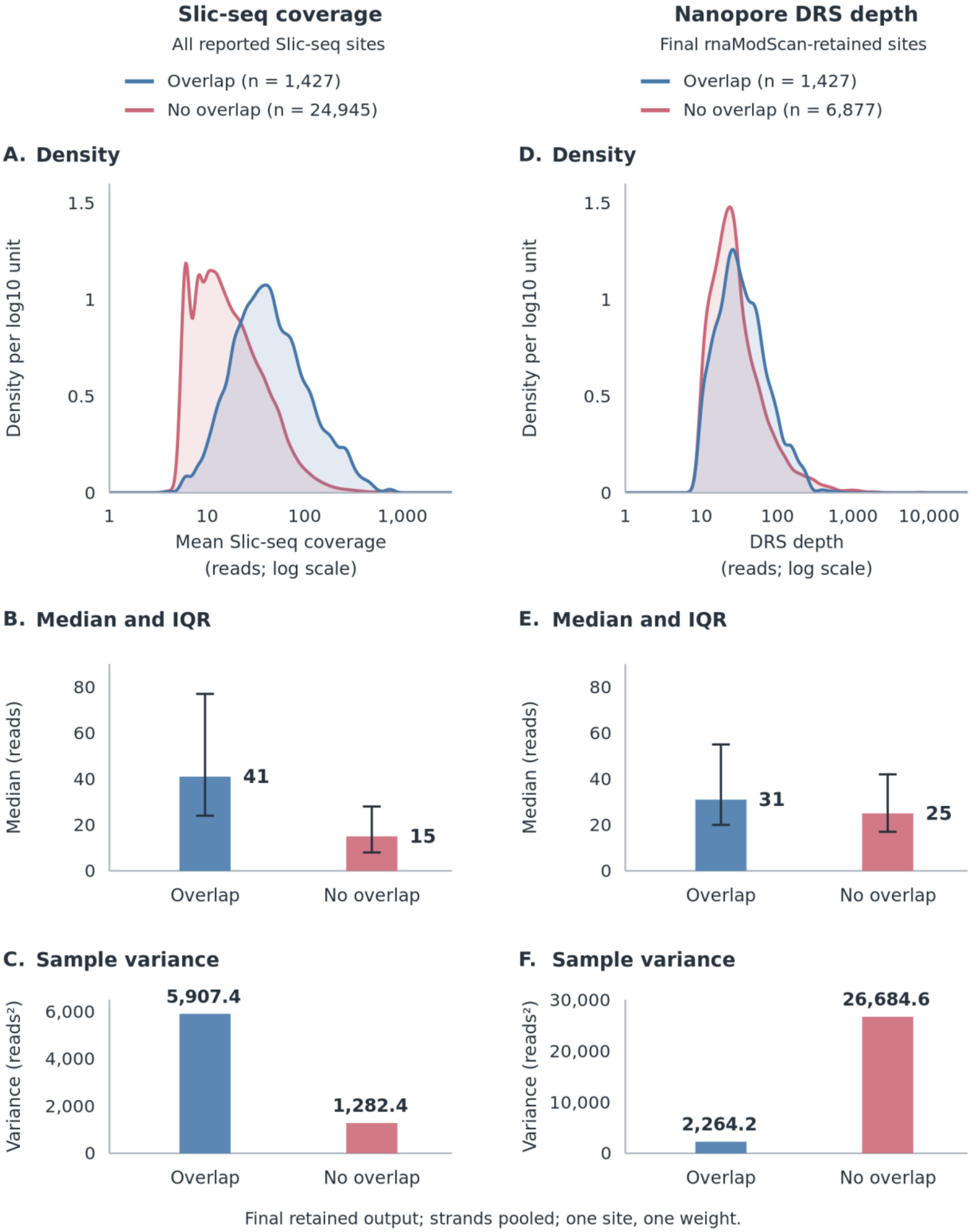

Supplementary Figure S8. Reciprocal Slic-seq coverage and DRS-depth comparisons using final reported inosine sites. Final rnaModScan reporting includes independent known-site retention: 8,304 sites comprise 8,290 classifier-retained sites plus 14 retained by known-site rules. These groups are separate from the classifier-only benchmarks. (A–C) Full HeLa Slic-seq catalogue: 1,427 sites overlap the final set and 24,945 do not. Each site contributes its mean available coverage from two published HeLa Slic-seq replicates; single-replicate sites use that value, and missing entries are not zero. (D–F) Final HeLa rnaModScan sites: 1,427 overlap Slic-seq and 6,877 do not. Each contributes its recorded read depth from the single DRS dataset, without replicate averaging. Overlap requires identical GRCh38 coordinate and strand. Both strands are pooled for display, with each site weighted once within its assay population. (A,D) Gaussian-kernel densities of log10 coverage, normalized within each group per log10 unit; one common pooled Scott bandwidth is used within each assay. The x-axes display reads on logarithmic scales. (B,E) Medians with interquartile-range whiskers. (C,F) Sample variance on the raw scale, using $n-1$ and $\text{reads}^2$. Logarithmic density axes do not transform the median or variance statistics. The assay-specific coverage levels and reciprocal population denominators differ, so absolute Slic-seq and DRS depths are not directly comparable. Overlap after reference-based retention is descriptive, not independent validation, and does not establish a causal coverage effect or demonstrate recovery with additional DRS reads. Overlap-associated coverage differences were assessed by two-sided rank-based Wald tests of $\theta=\Pr(X>Y)+0.5\Pr(X=Y)=0.5$ (X, overlap; Y, no overlap). Group-scaled U-statistic influence values were summed within chromosome-specific 10-kb blocks, defined by floor(BED start/10,000), combining strands. Standard errors were calculated by multiplying the sum of squared block influence totals by $G/(G-1)$ and taking the square root, where G is the number of occupied blocks (7,275 for Slic-seq; 3,355 for DRS). Two-sided normal-Wald P values were Holm-adjusted across the two assay comparisons. Slic-seq: $\theta=0.7905$, $P=2.86\times10^{-180}$; DRS: $\theta=0.5754$, $P=5.08\times10^{-7}$. These tests assess rank association, not equality of medians; full influence-function definitions and precision are provided with the source data. Source values are in worksheet S Fig 8.

### Supplementary Figure S9

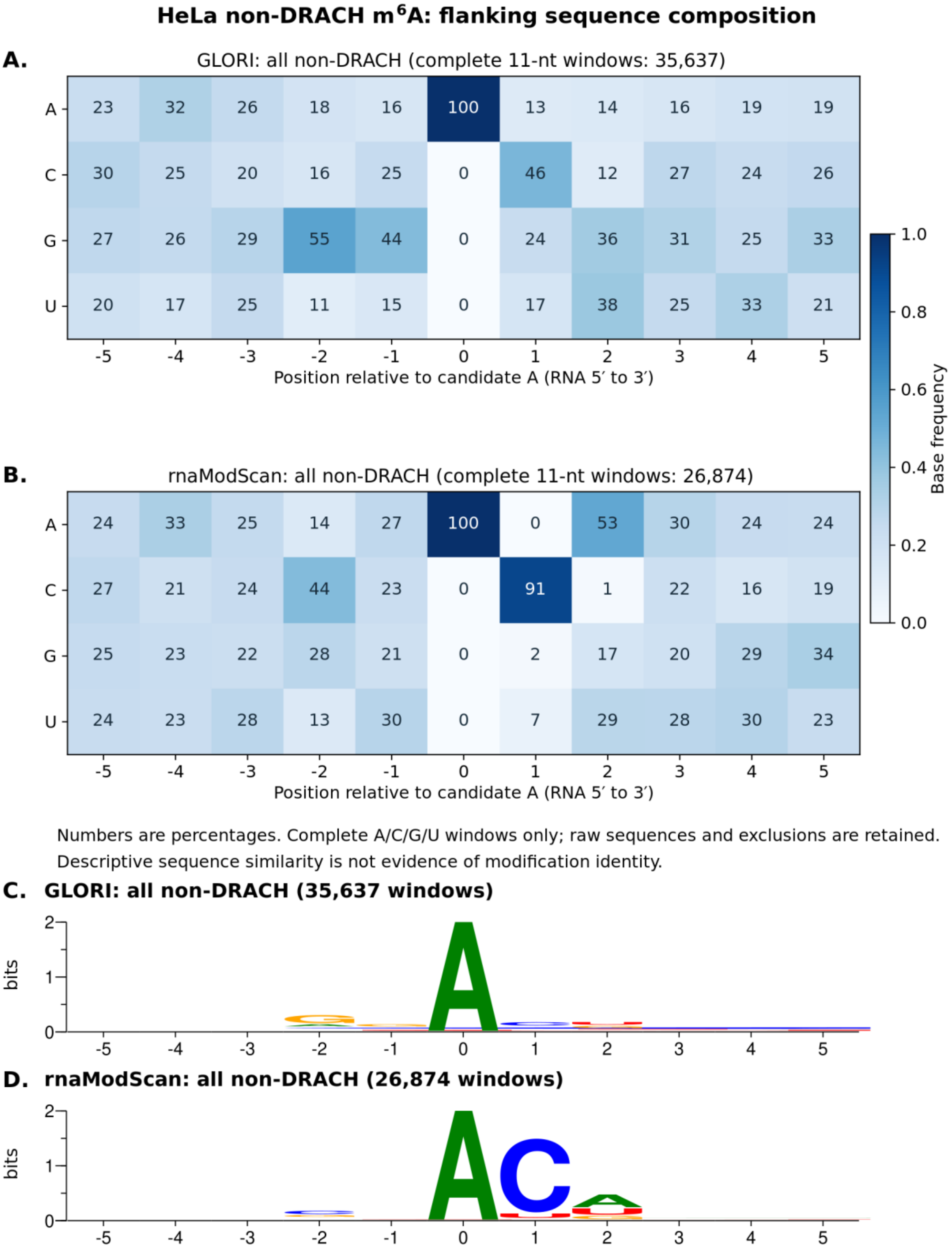


Supplementary Figure S9. Nucleotide composition around HeLa non-DRACH $m^6A$ candidates. Base frequencies in the complete (A) GLORI (35,637 windows) and (B) rnaModScan (26,874 windows) groups; cells show percentages. WebLogo plots for (C) GLORI and (D) rnaModScan. RNA-oriented windows span ±5 nucleotides; central A is fixed by candidate selection. Stack heights show information content (bits) against a uniform background without small-sample correction; letter heights reflect base frequencies. Groups share 5,532 sites. Base frequencies are provided in the S Fig 9 worksheet, and shared/exclusive subset counts are provided in Table S17.

### Supplementary Figure S10

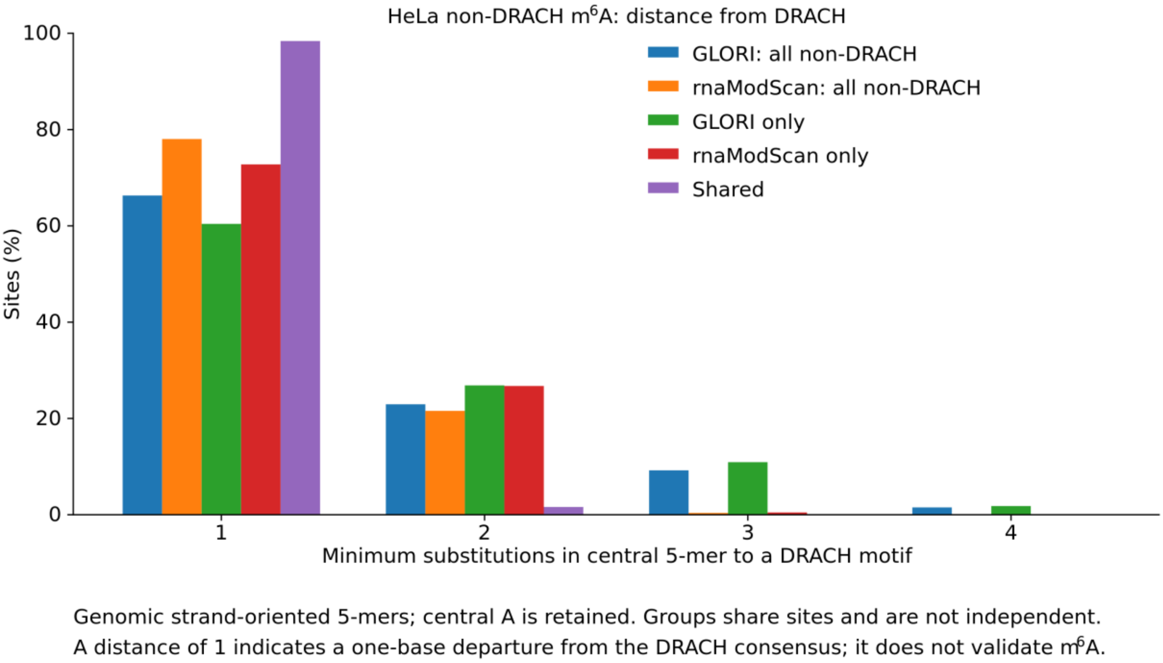


Supplementary Figure S10. Minimum substitutions from DRACH among non-DRACH $m^6A$ candidates. Each central 5-mer position incompatible with D/R/A/C/H contributes one substitution. Distance zero is excluded by the non-DRACH definition. Full GLORI, full rnaModScan, method-specific and shared subsets are shown (Tables S17–S18).

### Supplementary Figure S11

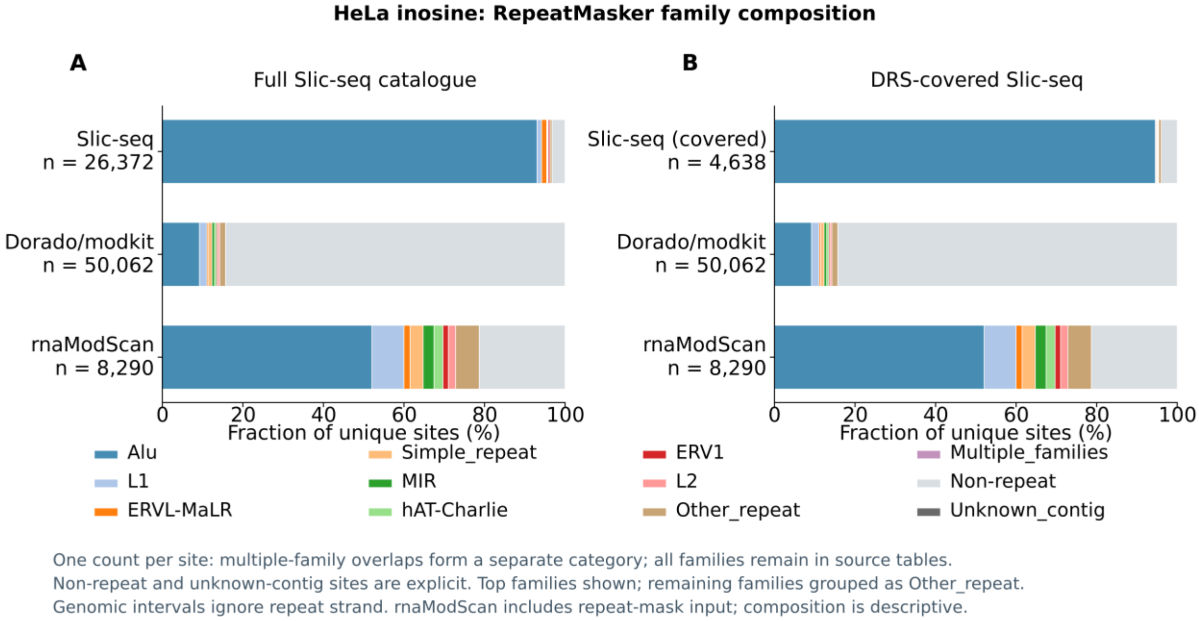



Supplementary Figure S11. HeLa inosine repeat-family composition. (A) Full Slic-seq and (B) DRS-covered Slic-seq are compared with original Dorado candidates and classifier-retained candidates. Unique sites are counted once; overlaps with multiple families form Multiple_families. Non-repeat and Unknown_contig are distinct categories. Any-Alu totals include multi-family sites with an Alu overlap.

### Supplementary Figure S12

**A.**

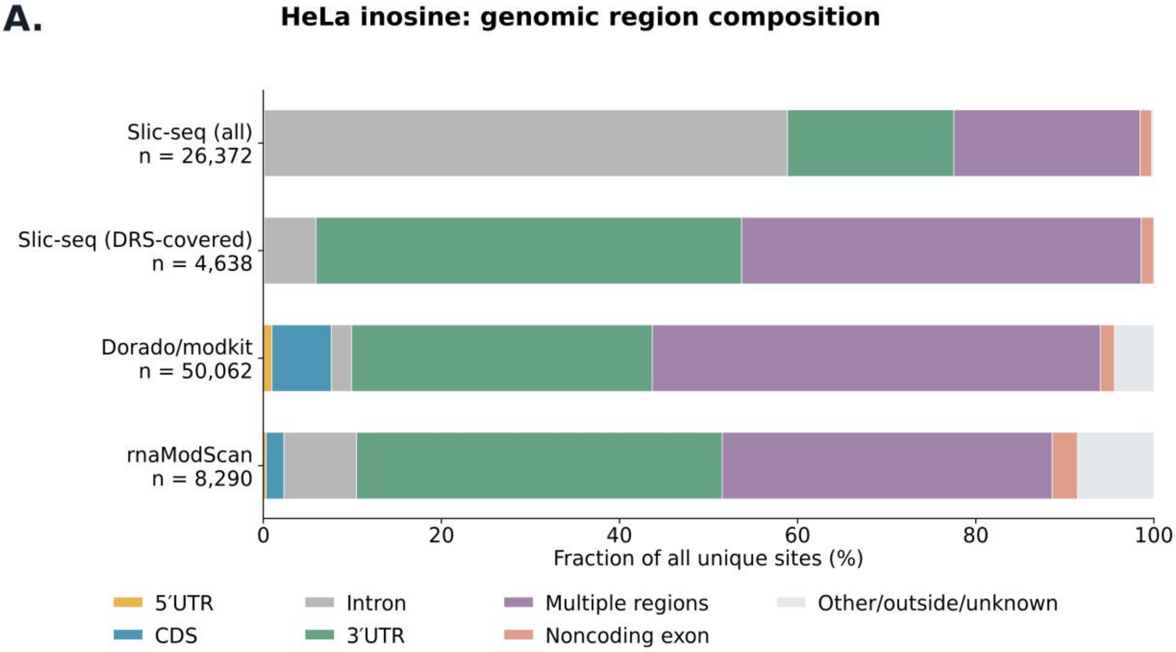



Same-strand GENCODE v44 isoforms; conflicting region labels form Multiple regions.
Every site contributes once; noncoding and other/outside/unknown sites remain in the denominator.

**B. Unambiguous CDS inosine sites**

| Method | Total CDS sites | RMBase matches |
| --- | --- | --- |
| modkit (Before) | 3,344 | 0 |
| rnaModScan (After)<br>classifier only | 166 | 0 |
| Slic-seq | 20 | 9 |

Supplementary Figure S12. HeLa inosine transcript regions and CDS database matches. (A) Full Slic-seq, DRS-covered Slic-seq, original Dorado/modkit candidates and classifier-retained sites annotated against all same-strand GENCODE v44 isoforms. Conflicting assignments form Multiple regions; noncoding exons are distinct from UTRs. Other-exon, outside-transcript and unknown sites are pooled for display and separated in Table S21. (B) Total sites annotated as CDS by every overlapping same-strand GENCODE v44 isoform and the subset matching RMBase 3.0; positions with any conflicting region annotation are excluded. rnaModScan denotes classifier output before independent reference retention; Slic-seq includes the full catalogue. The full RMBase 3.0 human inosine catalogue contained 304 such CDS sites among 144,122 entries under the same annotation, without a DRS-coverage restriction. RMBase pools human biosamples and is not a HeLa-specific truth set. Database absence alone does not establish a false call.

### Supplementary Figure S13

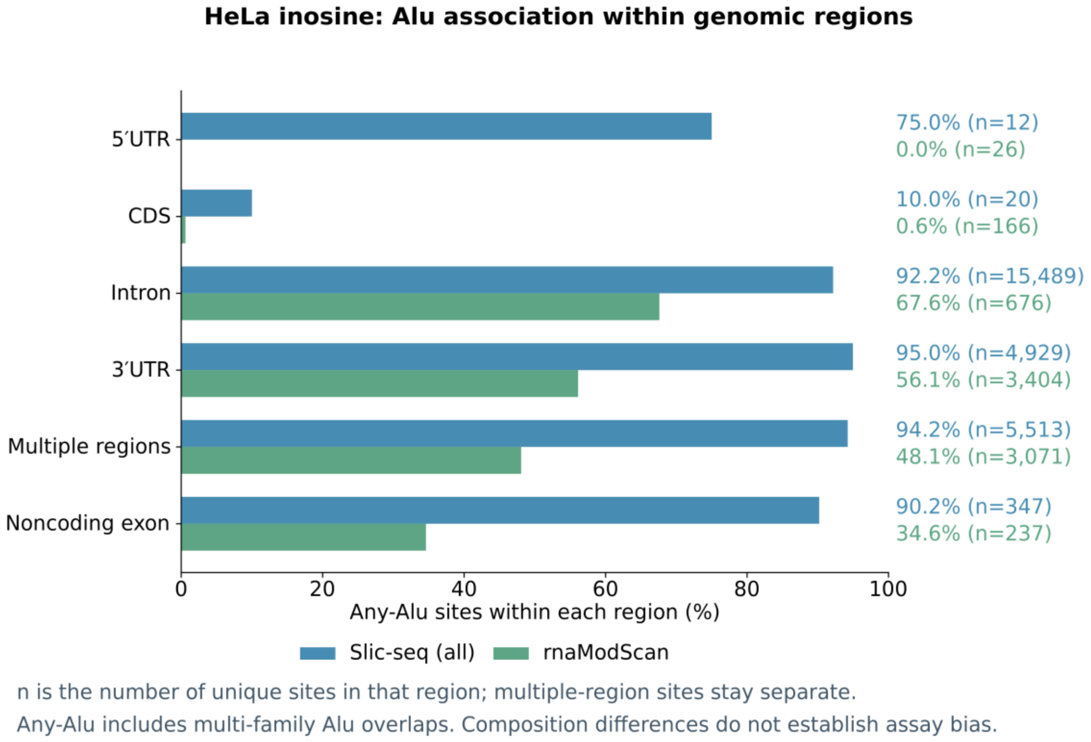


Supplementary Figure S13. Alu fractions within transcript regions. Numerators count any Alu overlap; denominators are all source-specific sites within each region. Labels give the regional site counts. Multiple regions preserves conflicting isoform assignments. Table S22 includes the full and covered Slic-seq sets, original Dorado candidates and rnaModScan predictions.

### Supplementary Figure S14

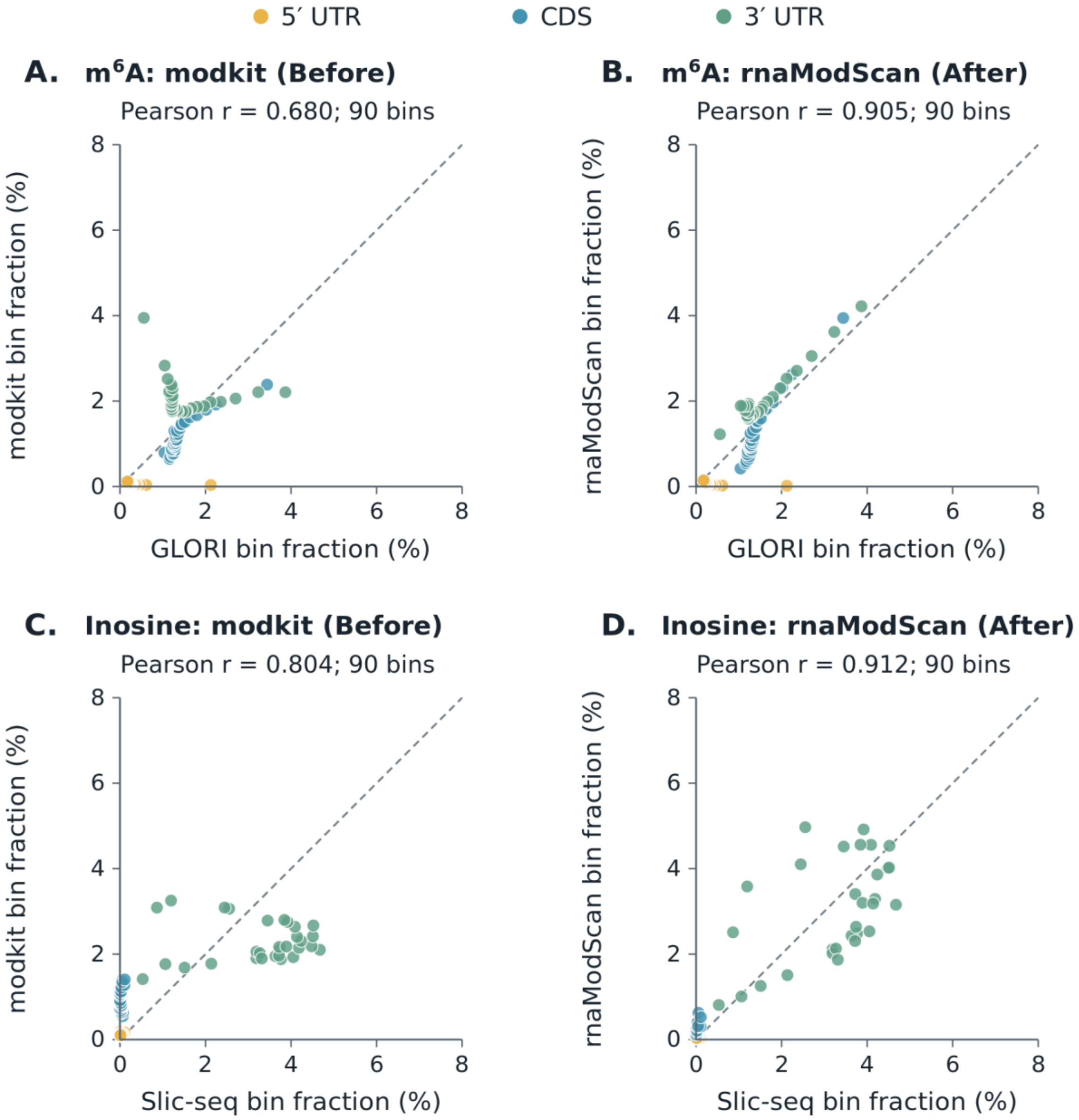



Supplementary Figure S14. Metagene-bin agreement with short-read reference profiles before and after filtering. All $m^6A$, including DRACH, compared with GLORI for (A) modkit (Before) and (B) rnaModScan (After). Inosine compared with Slic-seq for (C) modkit (Before) and (D) rnaModScan (After). Each panel contains the same 90 positional bins used in Figure 5C–D, with 30 bins per region; colors distinguish 5′ UTR, CDS and 3′ UTR. Axes show the percentage of each group’s plotted coding-exonic sites in a bin. Dashed lines indicate $y=x$. Pearson’s r is descriptive; bins are normalized and not independent. rnaModScan denotes classifier-retained sites before independent reference or motif retention. Complete bin values and source counts are in worksheet S Fig 14.

### Supplementary Figure S15

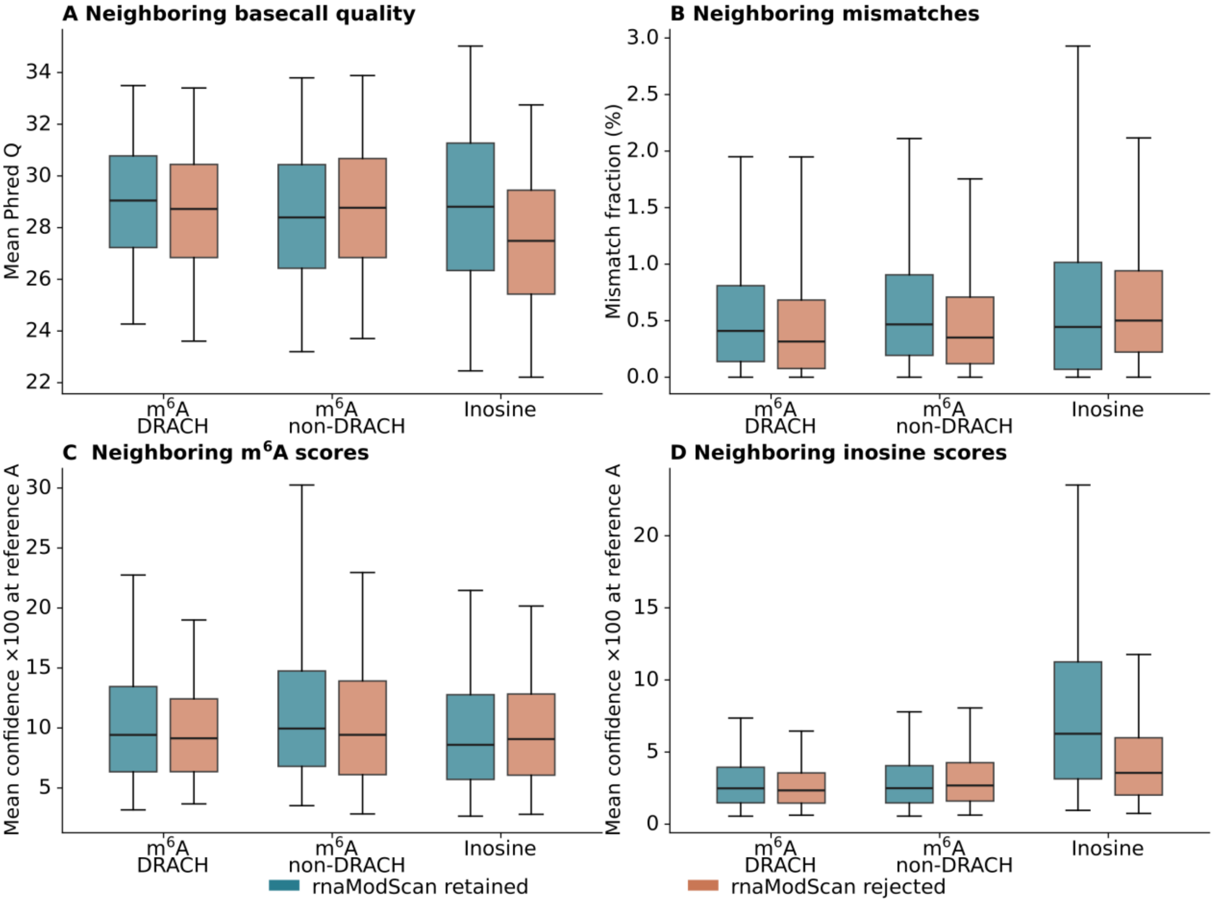


Supplementary Figure S15. Neighboring read features in retained and rejected HeLa candidates. (A) Mean Phred quality. (B) Mismatch fraction. Mean neighboring (C) $m^6A$ and (D) inosine scores at strand-oriented reference-A positions, displayed as ML/255 ×100. Sampled reads and noncentral offsets are averaged within sites, then sites receive equal weight. Boxes show the median and interquartile range; whiskers show the 5th/95th percentiles. Undefined summaries are excluded (Table S24).

### Supplementary Figure S16

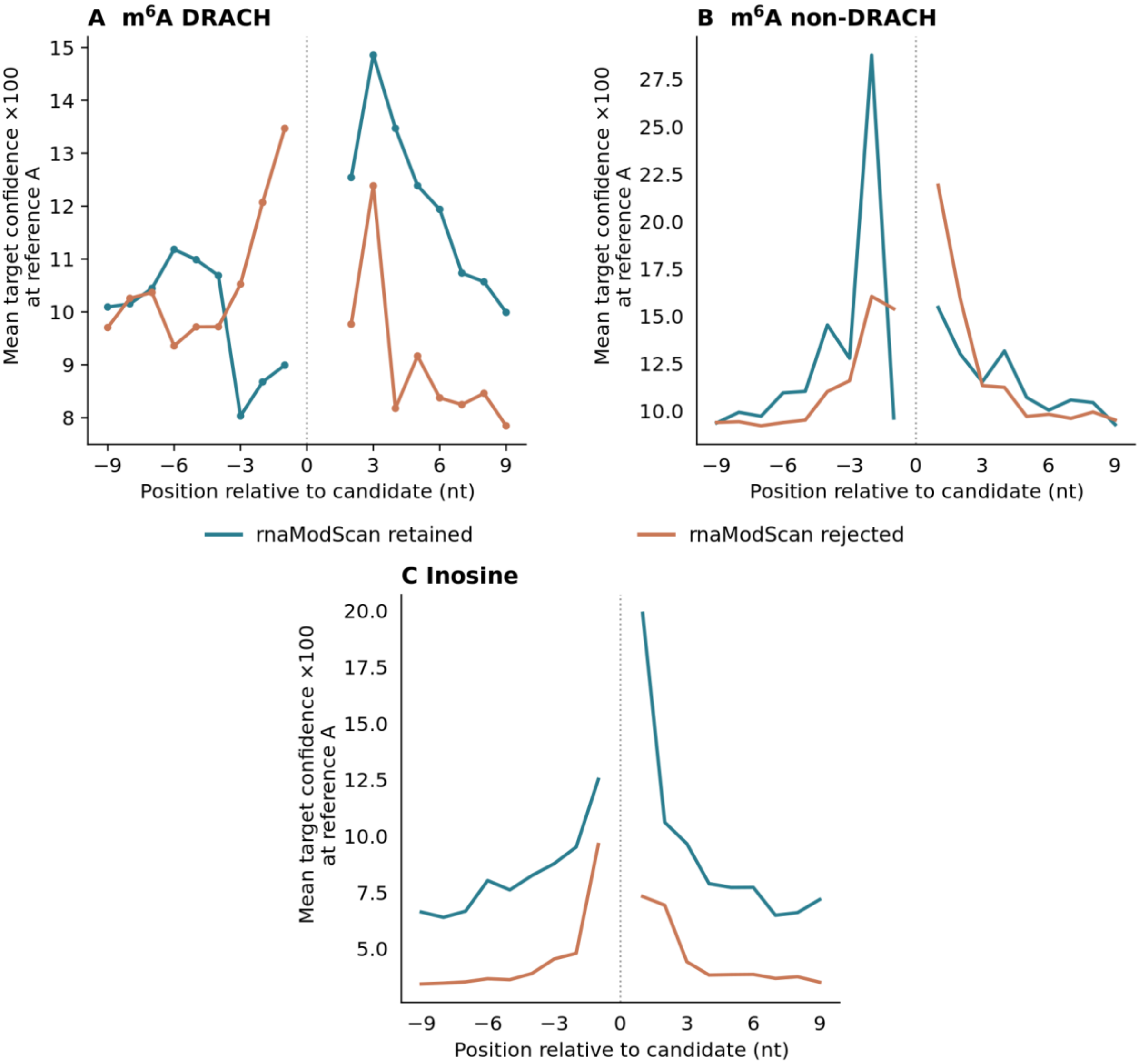


Supplementary Figure S16. Neighboring target-modification scores in HeLa cellular RNA. Panels compare classifier-retained and rejected candidates: (A) $m^6A$ scores for DRACH $m^6A$, (B) $m^6A$ scores for non-DRACH $m^6A$ and (C) inosine scores for inosine. At each noncentral offset, scores are averaged across sampled reads within sites and then across sites with a strand-oriented reference A. Displayed values are ML/255 ×100, with input zeros retained.

### Supplementary Figure S17

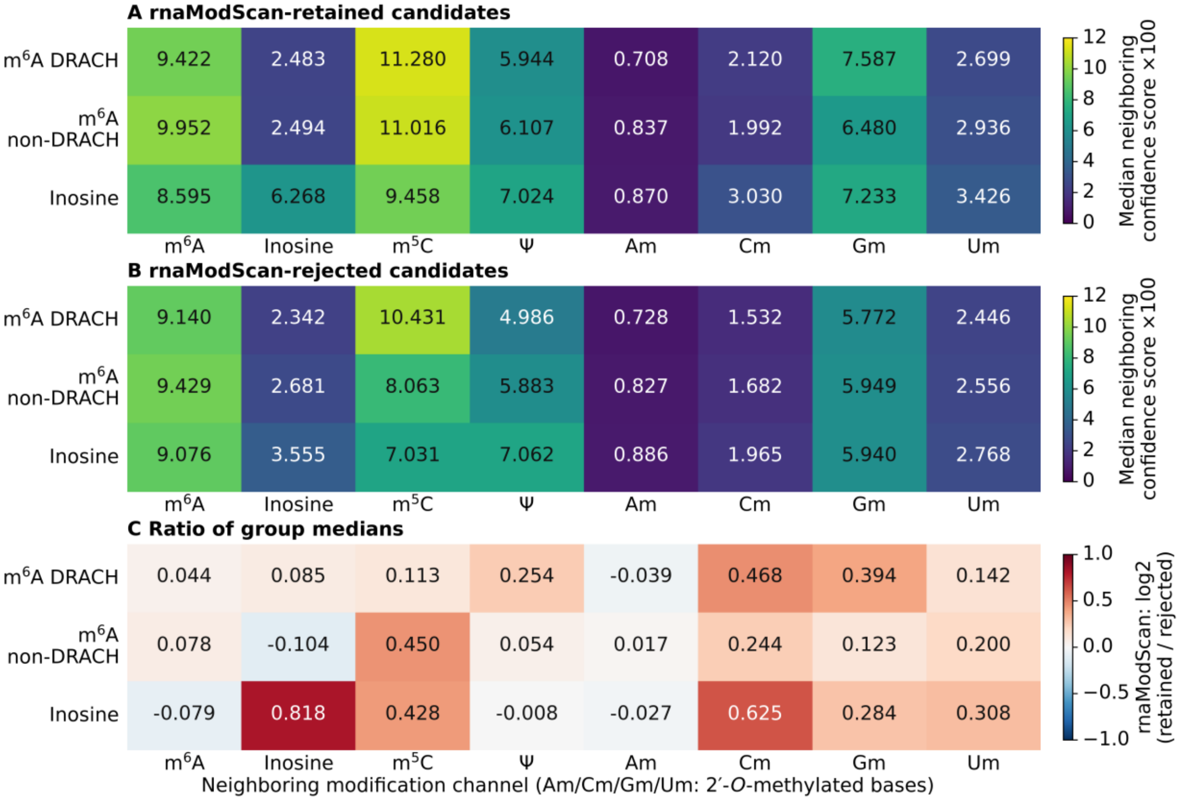


Supplementary Figure S17. Eight neighboring modification-score channels. Median site-level neighboring scores for (A) retained and (B) rejected candidates. Each site averages sampled reads at noncentral offsets over the channel’s canonical reference bases: A for $m^6A$/inosine/Am, C for $m^5C$/Cm, G for Gm and U for pseudouridine/Um. Scores use ML/255 ×100. (C) log2 retained/rejected median ratio; positive values indicate higher retained-group medians. Am/Cm/Gm/Um denote 2′-*O*-methylation.

### Supplementary Figure S18

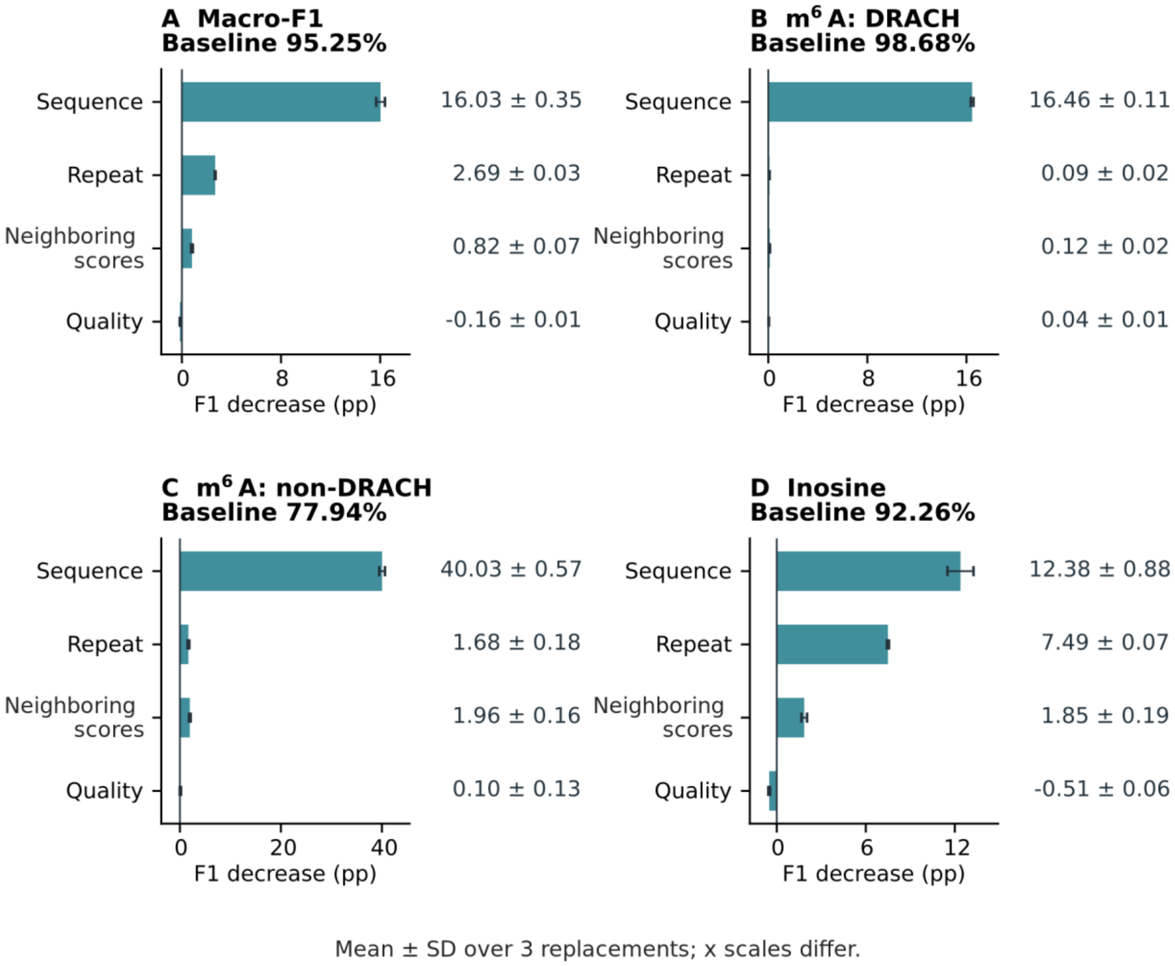


Supplementary Figure S18. Input-replacement tests of the fixed fold 0 classifier. All 109,747 test records are evaluated with unchanged weights. Panels show (A) macro-F1, (B) DRACH $m^6A$, (C) non-DRACH $m^6A$ and (D) inosine. Bars are baseline minus replaced-input F1, in percentage points (mean ± sample SD across three replacement draws). Positive values indicate a decrease. Neighboring scores replaces all eight modification scores together at noncentral positions. Baselines are shown in the panel titles; x-axis scales differ.

### Supplementary Figure S19

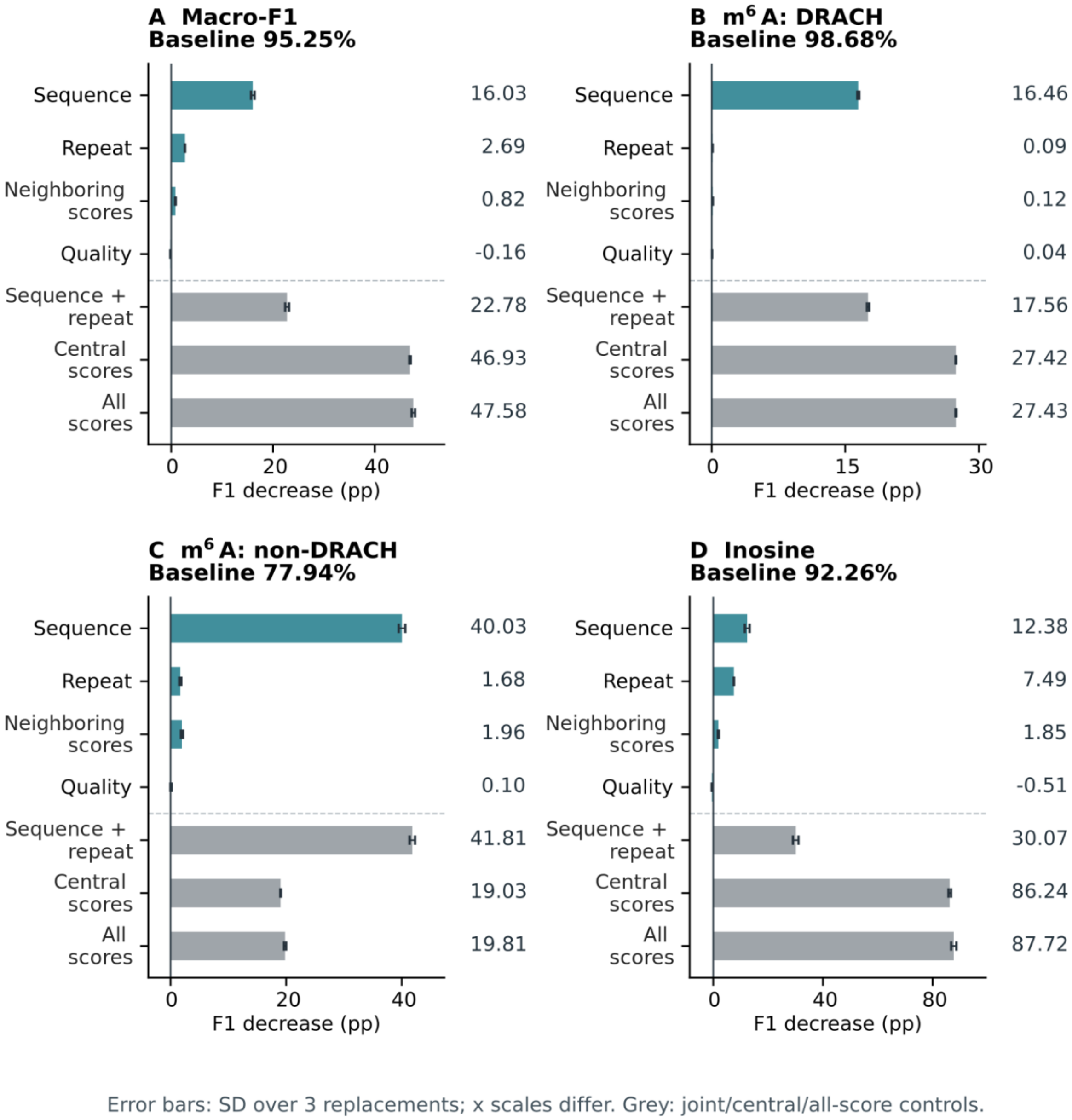


Supplementary Figure S19. All seven fixed-model input replacements, shown for (A) macro-F1, (B) DRACH $m^6A$, (C) non-DRACH $m^6A$ and (D) inosine. Primary replacements are shown in teal; combined sequence/repeat, central-score and all-position-score controls are gray. Central scores replaces all eight modification scores at the candidate base; All scores changes the entire window. Bars show mean ± sample SD F1 decreases across three draws, using the same fold 0 test set. Positive values indicate a decrease (Methods S11; Table S26).
